# Cell non-autonomous control of the sperm epigenome by Sertoli cell Amh production

**DOI:** 10.64898/2026.12.22.776112

**Authors:** Feng Wang, Qiangzong Yin, Fengyun Sun, Poonam Mehta, Robyn J. Eisert, Utana Umezaki, Marian Kalocsay, Oliver J. Rando, Ingolf Bach

**Affiliations:** Department of Molecular Cellular and Cancer Biology, University of Massachusetts Chan Medical School, Worcester, MA 01605, USA; Department of Biochemistry and Molecular Biotechnology, University of Massachusetts Chan Medical School, Worcester, MA 01605, USA; Department of Biological Chemistry and Molecular Pharmacology, Harvard Medical School, Boston, MA 01225, USA; Department of Experimental Radiation Oncology, The University of Texas, MD Anderson Cancer Center, Houston, TX 77030, USA

## Abstract

Paternal environmental exposures can program altered metabolic and behavioral traits in the next generation. A central question in these paradigms is how environmental conditions drive signaling cascades that ultimately alter the molecular contents of spermatozoa, and whether these pathways are confined to germ cells or whether signaling in somatic tissues plays some role in shaping the sperm epigenome. Here, we describe a new paternal genetic effect system, showing that male mice lacking the E3 ubiquitin ligase Rlim sire wild-type offspring that exhibit significant resistance to high fat diet-driven weight gain. Using a variety of tissue-specific *rlim* conditional knockouts (cKOs), we show that Rlim function is specifically required in Sertoli cells – a somatic testicular cell type – for normal metabolic responses in F1 offspring. Loss of *rlim* leads to compromised androgen signaling in Sertoli cells, leading to overexpression of the key reproductive hormone Anti-Mullerian hormone (Amh) as a result of weakened *Amh* downregulation during puberty. The resulting elevation in Amh levels is sufficient to modulate offspring metabolic traits, as transgenic overexpression of *Amh* in fathers programs altered weight trajectories in wild-type offspring. Turning to the molecular changes in sperm with the potential to influence offspring metabolism, we find that increased Amh levels – whether caused by *rlim* cKOs, by transgenic *Amh* overexpression, or by injecting recombinant Amh into wild-type males – drive a dramatic increase in the abundance of mitochondrial tRNA fragments, which have previously been linked to paternal control of offspring metabolism. Together, our data define a pathway for cell non-autonomous control of sperm molecular contents via Sertoli cell production of Amh, nominating Amh as a promising nexus which could integrate multiple environmental influences to modulate the sperm epigenome.

## INTRODUCTION

It is now widely accepted that a father’s exposure history can impact a variety of phenotypes in the next generation. Paternal dietary challenges, stress experiences, exposure to xenobiotics, and advanced paternal age have all been shown in mouse studies to impact metabolism, behavior, and other traits in F1 offspring ^1^. In addition to environmental exposures, paternal *genetic* lesions – even those that are not passed on to the next generation – can affect disease risk in children ^2–6^. Despite increasing acceptance of these core phenomena, little is known regarding the detailed mechanistic basis by which paternal genotype, or environmental exposures, control offspring traits. In many cases, in vitro fertilization or intracytoplasmic sperm injection have been used to separate sperm-mediated effects from seminal fluid and other influences, showing that at least some paternal exposure information is indeed carried in sperm ^7–12^. Beyond these basic constraints, however, key questions remain: 1) How do paternal genetics or experiences affect the molecular contents of sperm; 2) How do molecular changes in sperm affect gene regulation or epigenetic modifications in the zygote; 3) How do early changes in preimplantation development drive lasting changes to fetal development that ultimately alter adult physiology? We focus here on the first question: how do webs of signaling pathways, within or between different tissues ^13^, control the molecular payload of mature spermatozoa?

The X-linked gene *Rlim* encodes a widely expressed E3 ubiquitin ligase that acts as a transcriptional regulator ^14–18^. In mice, *rlim* deletion in oocytes results in peri-implantation lethality specifically of female F1 embryos. This is due to defective imprinted X chromosome inactivation in preimplantation embryos and in placental trophoblast ^19–22^. In contrast, males systemically lacking Rlim survive to adulthood but are mildly sub-fertile. Conditional deletion analyses showed that the lack of *Rlim* in developing germ cells is responsible for this subfertility, which is accompanied by increased numbers of malformed sperm exhibiting duplicated axonemes, and large and persistent cytoplasmic droplets ^23^. Recently, we have also provided evidence for metabolic functions of Rlim both in female and male mice. *rlim* KO animals are lean, reflecting disturbed body weight homeostasis including reduced food consumption. Conditional knockout studies reveal that these metabolic phenotypes reflect *Rlim* functions in GABAergic neuron subtypes in the hypothalamus ^24^.

Here, we describe an intergenerational effect of paternal *rlim* deletion, documenting a dramatic resistance to weight gain in response to a high fat dietary (HFD) challenge, in F1 offspring of *rlim* knockout males. We find that this specifically requires Rlim function in Sertoli cells, a somatic cell type of the testis that functions as the germline stem cell niche and envelops and supports mammalian sperm during the process of spermatogenesis. Loss of Rlim in Sertoli cells is sufficient to direct multiple metabolic traits in offspring, and we extensively characterize the transcriptional, proteomic, and metabolomic effects of Rlim loss in these cells. We show that Rlim is required for robust androgen responsiveness, and as a result knockout animals exhibit delayed repression of the key reproductive hormone Amh – normally secreted by Sertoli cells to prevent development of female somatic reproductive tissues – during puberty.

Postpubertal Amh overexpression is in turn sufficient to drive intergenerational metabolic changes, as F1 offspring of male mice overexpressing Amh exhibit similar metabolic phenotypes to those observed in the *rlim* cKO offspring. Finally, we link *rlim* cKO, and Amh overexpression, to global changes to the small RNA payload of mature sperm, with a dramatic increase in levels of mitochondrial tRNA fragments accompanied by a modest but significant downregulation of nuclear tRNA fragments. Taken together, our findings outline a novel and robust genetic effect system for paternal effects in mammals, and provide definitive evidence for cell non-autonomous control of the germline epigenome in mammals.

## RESULTS

### Intergenerational effects of rlim knockout on metabolic traits in offspring

In order to explore the functions of Rlim in male animals, we recently generated whole-animal knockouts where the *Rlim*-*LoxP* allele (*Rlim fl*/Y) ^20,21^ is deleted using the early embryonic *Cre* driver *Sox2*:*Cre*, finding that these *rlim* KO males are lean compared to *Rlim*-*LoxP* controls ^24^. Given the significant metabolic perturbations observed in *rlim* KO males, coupled with the well-established links between paternal nutrition and offspring metabolism ^25–28^, we were motivated to explore whether this genetic lesion might also have an epigenetic effect on the next generation. We therefore crossed *Rlim fl*/Y; *Sox2*:*Cre* +/- animals (hereafter *rlim^Sox^*^2^ KO) to wild-type females, then focused phenotypic analysis on male offspring negative for the *Cre* transgene; as Rlim is encoded on the X chromosome, male offspring (which inherit the paternal Y chromosome) are genetically wild-type (**Fig. 1A**).

**Figure 1.**
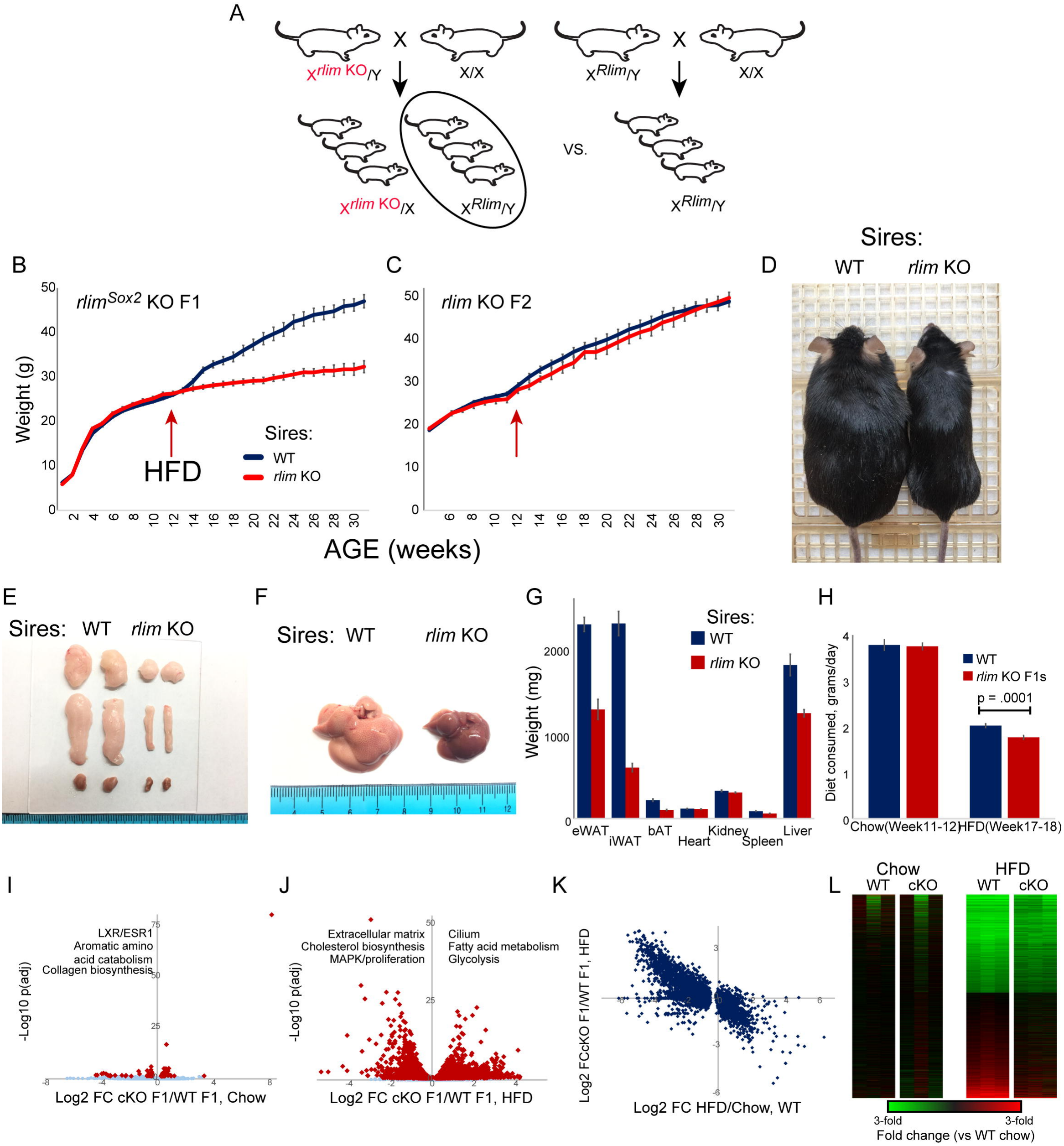
Intergenerational effects of *rlim* knockout on offspring metabolism. A) Schematic of genetic crosses used to produce WT F1 offspring of *rlim* KO fathers. As *Rlim* is encoded on the X chromosome, male offspring of *rlim* KO fathers are genetically wild-type. B) Weight trajectories for male offspring of WT males, or *rlim^Sox^*^2^ KO males, on chow diet, or at varying times after high fat dietary (HFD) challenge (indicated with vertical red arrow), as indicated. X axis shows F1 animal’s age in weeks, y axis shows weight in grams. C) Normal weight trajectories in F2 offspring of *rlim^Sox^*^2^ KO males. D) Images of representative male F1 offspring of WT or *rlim* KO males following 16 (from week 8 to week 24 of age) weeks of high fat dietary challenge. E-F) Images of liver (F) and key adipose depots (E) taken from WT and *rlim* KO offspring following 16 weeks of HFD challenge. G) Weights of various organs isolated from WT and *rlim* KO animals following 16 weeks of HFD challenge. H) Reduced food intake in *rlim* KO males, with weight of diet consumed measured every day across two weeks of chow or HFD consumption, as indicated. I-J) Volcano plots show RNA-seq data for white adipose tissue (WAT) isolated from F1 offspring produced by mating control females to *rlim* cKO (*rlim^Amh^*, described in Fig. 2 but data included here as part of the F1 metabolic phenotype) or control males. Offspring were either raised to 12 weeks of age on control chow (I) or challenged with HFD from 8 weeks to 12 weeks (J). In each case, volcano plot shows the log2 fold change (*rlim* F1/Ctrl F1, x axis) vs. −log10 p adjusted (DESeq2), y axis. A handful of significantly-enriched gene ontology (GO) categories are listed among the up- and down-regulated genes for each volcano plot. K) Scatterplot shows effects of HFD challenge on WAT gene expression in WT offspring (x axis, log2 FC HFD/chow) compared to the effect of paternal *rlim* status on gene expression in F1s subject to HFD challenge (y axis). Significant anticorrelation shows that effects of HFD on WAT gene expression are relatively blunted in *rlim* F1 offspring. L) Heatmaps show mRNA abundance in WAT from WT or *rlim* F1 offspring, on control chow or following HFD challenge, normalized to the WT chow average. Notable here is a diminished HFD response of *rlim* F1 offspring, relative to WT offspring.

Weight trajectories are among the most commonly affected traits in paternal exposure paradigms ^10,12,29–32^, offering the convenience of repeated measurements across lifespan without sacrificing animals. We find that paternal *Rlim* status had no effect on weight trajectories of offspring raised on chow diet (**Fig. 1B**). However, subjecting offspring to a high fat dietary (HFD) challenge revealed significantly reduced weight gain in the *rlim^Sox^*^2^ KO F1 offspring relative to WT control offspring (**Figs. 1B-D**). This difference in weight gain largely reflects altered adiposity: while organ weights including heart, kidney and spleen remained unchanged, *rlim^Sox^*^2^ KO F1 offspring displayed significantly reduced adipose tissue mass – including epididymal (eWAT), inguinal (iWAT), and brown adipose tissue (BAT) – as well as decreased hepatic lipid loads (**Figs. 1E-G**). Measuring food intake, we found that *rlim^Sox^*^2^ KO F1 offspring consumed similar amounts of normal chow diet as control offspring, but upon diet shift to HFD the *rlim* KO offspring in the same cohort consumed significantly less food (**Fig. 1H**), providing at least a partial explanation for the lean phenotype.

Thus, *rlim^Sox^*^2^ KO F1 offspring are resistant to diet-induced obesity and hepatic steatosis. Moreover, this effect was limited to a single generation – representing *inter*generational epigenetic inheritance rather than *trans*generational inheritance – as weight trajectories were identical to controls in F2 offspring (**Fig. 1C**).

### Molecular correlates of the F1 reprogrammed state

To broadly survey the molecular pathways altered in F1 animals, we obtained a range of tissues from F1 offspring of either *rlim* cKO (the specific cKO is described below) or WT sires (**Supplemental Table S1**). F1 offspring were either raised on standard chow prior to sacrifice, to capture epigenetic effects on gene regulation in the absence of dietary challenge, or subject to high fat diet (HFD) challenge from weeks 8 to 12, to define differences in responses to HFD between these two cohorts. We gathered a number of metabolic tissues from these offspring, including white adipose tissue (WAT), liver, and skeletal muscle, along with additional tissues including kidney, spleen, and hypothalamus, and carried out mRNA-seq to provide a high-dimensional molecular phenotype of the reprogrammed state of these F1 offspring.

As expected, we find far fewer significant paternal genetic effects on gene regulation in the tissues of animals raised on control diet than in tissues obtained from HFD-challenged animals (**Supplemental Table S1**). This is illustrated for WAT in **Figs. 1I-J**, where we find 86 genes significantly misregulated under control conditions, and 3472 misregulated following HFD challenge. This was expected given the dramatic differences in weight in HFD-fed offspring (**Fig. 1B**); gene expression changes following HFD challenge presumably reflect extensive secondary effects of the differences in weight gain between WT and *rlim* F1 offspring. Indeed, we find that the effects of paternal *Rlim* status on WAT gene expression in HFD-challenged offspring are significantly anticorrelated with the effects of HFD in WT offspring (**Figs. 1K-L**); in other words, the majority of gene expression changes observed in HFD-challenged *rlim* F1 animals compared to HFD-challenged controls represent a blunted organismal response to HFD. A similar pattern plays out across other tissues (**Supplemental Fig. S1**), where we uniformly find more substantial changes to gene regulation in *rlim* F1 offspring following HFD challenge than observed under control conditions. In addition, we typically find more extensive gene expression changes in key metabolic tissues – WAT, liver, and skeletal muscle – than in tissues like kidney, spleen, or hypothalamus. These data are broadly consistent with the notion that gene expression changes following HFD challenge likely reflect extensive secondary effects of altered physiology in *rlim* cKO F1 offspring, providing both independent replication of the altered response to HFD, as well as identifying subtle yet significant molecular changes even prior to HFD challenge.

### Rlim function in Sertoli cells controls metabolic traits in the F1 generation

Having defined a suite of metabolic changes in the WT offspring of *rlim* KO fathers, we next sought to determine the tissue of origin responsible for the intergenerational effects of *rlim* deletion: where is Rlim activity in fathers required to influence metabolic traits in the next generation? *Rlim* is prominently expressed in multiple regions of the brain, including the hypothalamus ^24^, as well as in the testis where it is expressed both in developing germ cells and in the Sertoli cells which envelop developing sperm and which form the germline stem cell niche (**Fig. 2A**). As noted above, our initial hypothesis was motivated by the observation that *rlim^Sox^*^2^ KO males are themselves lean ^24^; we speculated that effects of paternal *rlim* KO on F1 offspring might therefore simply reflect altered metabolism in these fathers, which could program intergenerational metabolic effects via the same pathways affected by paternal dietary challenges ^1^. As previously reported ^24^, deletion of *rlim* in neural cell types using *Nes*:*Cre* is sufficient to induce leanness in cKO male animals; nonetheless, here we find that F1 offspring of *rlim^Nes^* males exhibit indistinguishable weight trajectories – both on chow and following HFD challenge – to the offspring of WT males (**Figs. 2B-C**). Thus, the intergenerational effect of *rlim* KO is not simply a secondary effect of the metabolic alterations observed in fathers. We next tested the hypothesis that Rlim function in developing germ cells might be responsible for the intergenerational effects of *rlim* KO on the next generation. We have previously characterized *rlim^Ngn^*^3^ cKO animals lacking Rlim in developing sperm, showing that these animals are subfertile, with significantly elevated numbers of morphologically abnormal sperm with two centrioles, or unusually large cytoplasmic droplets ^23^. However, deletion of *Rlim* in developing germ cells had minimal effect on weight trajectories in F1 offspring (**Fig. 2D**), arguing against a sperm-autonomous function for Rlim in programming F1 offspring.

**Figure 2.**
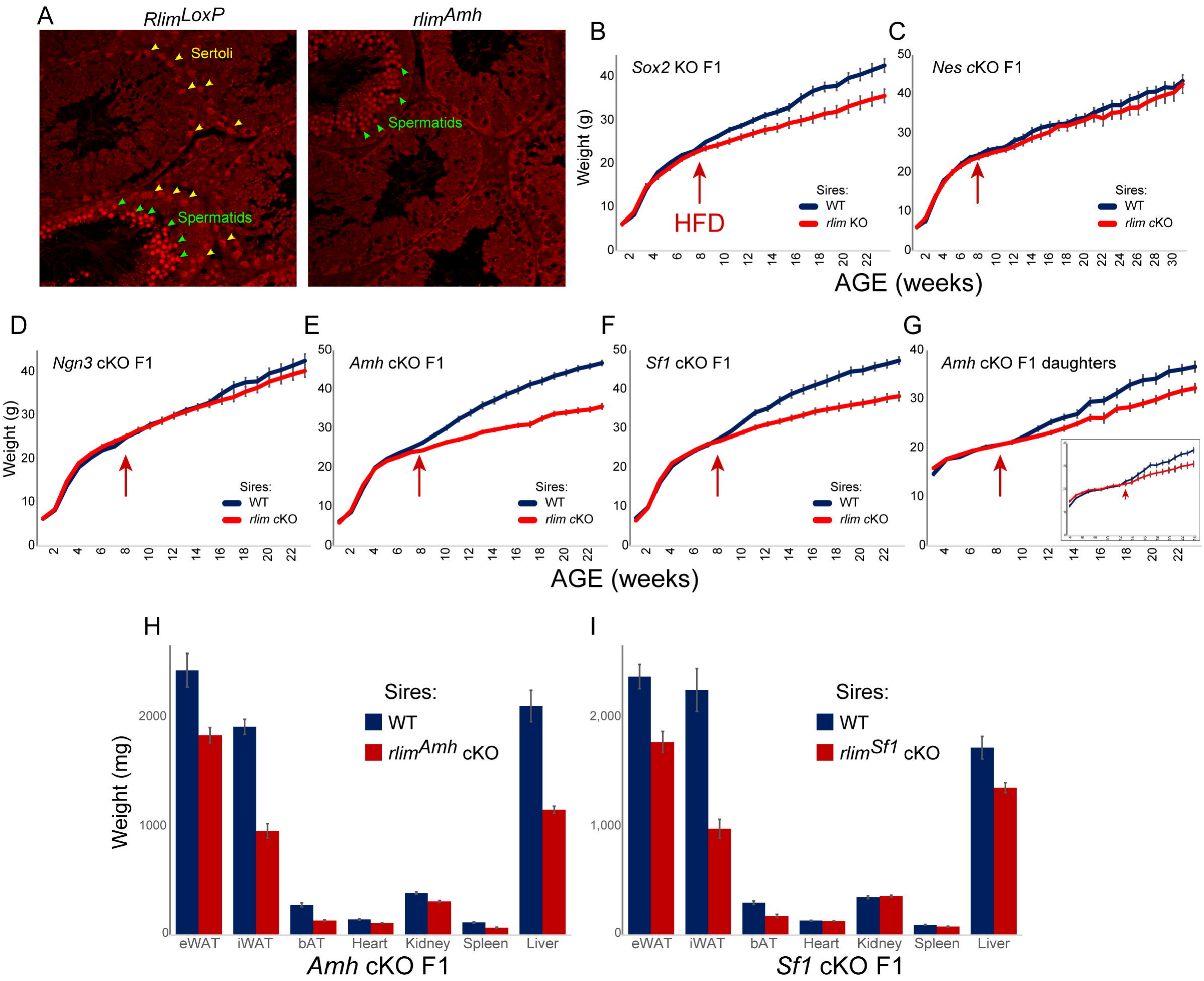
Rlim function in Sertoli cells controls offspring metabolism. A) Immunofluorescence showing *Rlim* expression in the testis in WT and in *rlim^Amh^* cKO animals. Arrows highlight Rlim expression in selected Sertoli cells (yellow arrows) and round spermatids (green arrows). B) Weight trajectories for WT and *rlim^Sox^*^2^ KO animals, plotted as in Fig. 1B**-C**, although here the HFD challenge was introduced at 8 weeks (vs 12 weeks for Fig. 1). C-F) Weight trajectories for male offspring of various *rlim* cKO animals, generated using the indicated Cre drivers. G) Intergenerational effects of *rlim^Amh^* cKO on daughters – in this cross, Sertoli cell-specific *rlim* deletion does not affect the *Rlim-LoxP* allele inherited through the germline, so female offspring of *rlim* cKO males can be compared to heterozygous *Rlim*-*LoxP* animals generated from Cre-negative fathers. Inset shows a second replicate set of *rlim^Amh^* cKO daughters, with HFD challenge starting at 12 weeks rather than 8 weeks. H-I) Organ weights for *rlim^Amh^* cKO (H) and *rlim^Sf^*^1^ cKO (I) offspring, showing similar phenotypes to those observed for *rlim^Sox^*^2^ cKO offspring (Fig. 1H).

Finally, to explore any potential role for *Rlim* in Sertoli cells in this system, we generated *rlim* cKO animals using the Sertoli cell-specific *Amh*:*Cre* driver. Remarkably, conditional *rlim* deletion in Sertoli cells (**Fig. 2A**) was sufficient to drive resistance to HFD-dependent weight gain in F1 offspring (**Figs. 2E-G**), with similar effects on adipose depot sizes to those observed for F1 offspring of the whole-animal *rlim* KO males (**Figs. 2H-I**). To rigorously confirm the role for Rlim in Sertoli cells, we also generated Sertoli cell-specific *rlim* cKO animals using the alternative *Sf1*:*Cre* driver, which is less specific than *Amh*:*Cre* – *Sf1*:*Cre* also drives recombination in hypothalamic neurons of the ventromedial nucleus, anterior pituitary, and adrenal cell types, as well as Leydig cells ^33^ – but nonetheless represents an independent *Cre* driver with confirmed penetrant activity in Sertoli cells ^23^. As seen for offspring of *rlim^Amh^* males, HFD-challenged *rlim^Sf^*^1^ offspring were also lean with diminished adipose depots (**Figs. 2F, I**), confirming the key function for Rlim in Sertoli cells in programming offspring metabolism. Importantly, the specific requirement for Rlim in Sertoli cells also allowed us to assay intergenerational effects on WT daughters, as the *Rlim*:*LoxP* allele on the X chromosome remains intact in sperm from Sertoli cell-specific *rlim^Amh^* animals. We find that WT daughters of *rlim^Amh^* males are indeed resistant to weight gain when challenged with HFD, similar to their male littermates (**Fig. 2G**).

Together, these results provide a definitive genetic identification of cell non-autonomous communication in controlling offspring health and disease.

### Molecular characterization of rlim cKO effects in Sertoli cells

We next set out to ask how Rlim function in Sertoli cells influences developing sperm to program offspring metabolism. First, to identify the molecular consequences of Rlim loss, we isolated Sertoli cells from *rlim^Amh^* cKO *GFP^Amh^* (*Rlim fl/*Y; *Amh:Cre* +/-; *EGFP fl-STOP-fl* +/-) and matched *GFP^Amh^* control animals carrying a WT *Rlim* allele (*Rlim* WT/Y; *Amh:Cre* +/-; *EGFP fl-STOP-fl* +/-), and characterized changes to mRNA, protein, and polar metabolite levels (**Supplemental Tables S2-4**). Our mRNA-seq data reveal 880 genes significantly-misregulated in *rlim*^Amh^ cKO cells (**Fig. 3A, Supplemental Table S2A**); changes in mRNA abundance were significantly correlated with altered protein abundance (**Supplemental Fig. S2A, Supplemental Table S3**), providing strong independent support for our measurements.

**Figure 3.**
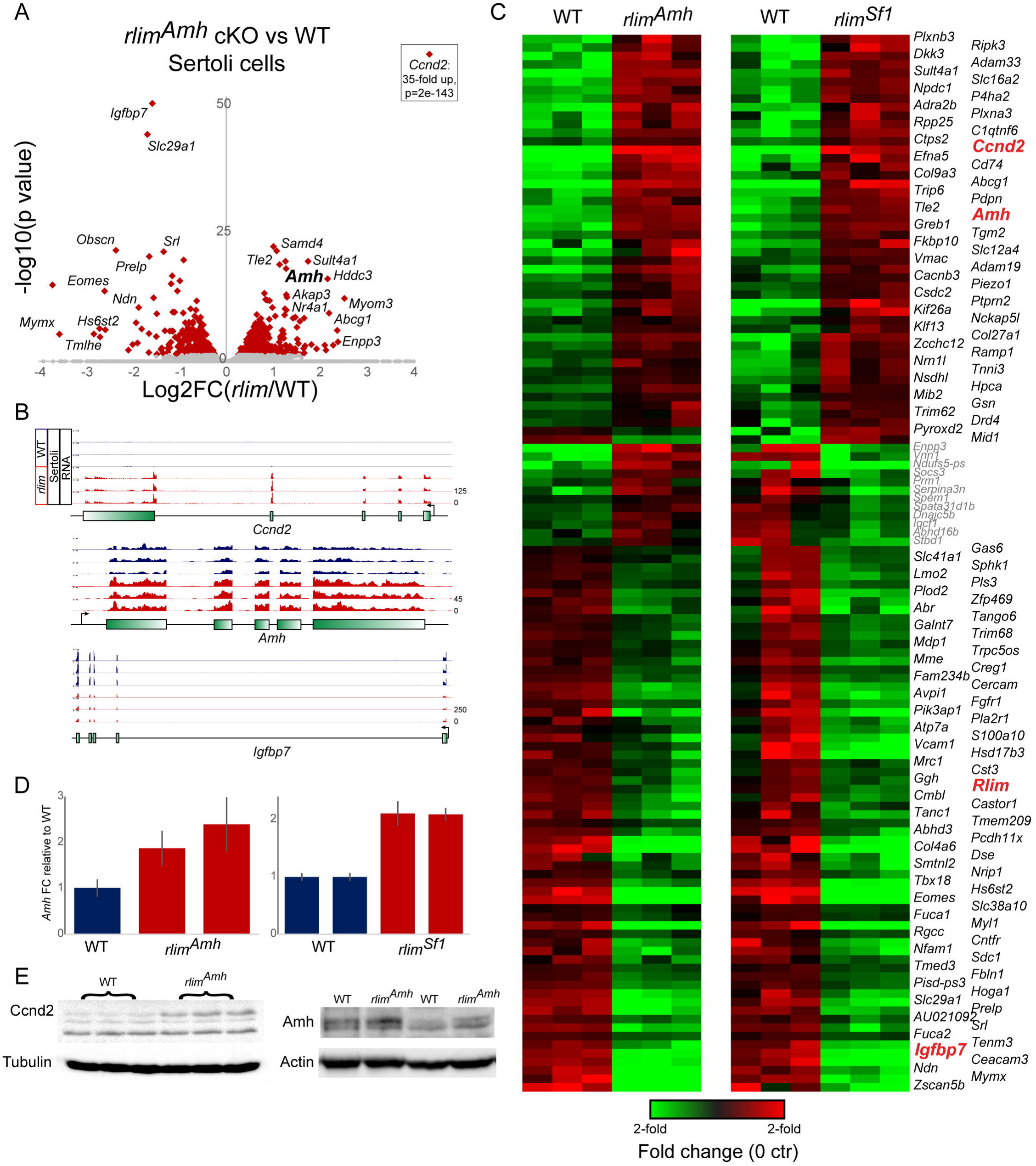
**Molecular characterization of *rlim* cKO Sertoli cells.** A) Significant effects of *rlim* cKO on mRNA abundance in Sertoli cells. Volcano plot shows log_2_ fold change in mRNA abundance between Sertoli cells isolated from *rlim^Amh^* cKO animals and matched WT (*Amh*:*Cre*, *Rlim* WT) animals on the x axis, with the − log_10_ p value for statistical significance for altered gene expression shown on the y axis. 880 genes are significantly affected in *rlim^Amh^* cKO Sertoli cells. *Ccnd2* is boxed to indicate that it falls far outside the scale of both x and y axes. *Amh* is discussed in detail in the text and is therefore highlighted in bold. B) Genome browser tracks for several exemplar Rlim-regulated genes in Sertoli cells. mRNA abundance tracks are shown for WT (blue) and *rlim^Amh^* (red) cKO animals. C) Significantly affected genes common to two *rlim* cKO backgrounds. Heatmap shows mRNA abundance in Sertoli cells isolated from paired WT and *rlim* cKO males generated using either the *Amh*:*Cre* driver or the *Sf1*:*Cre* driver, as indicated (see also **Supplemental Fig. S2B**). Genes of particular interest are indicated with red text labels. D) q-RT-PCR validation of *rlim* cKO effects on *Amh* in the indicated cKO models. E) Western blots confirming the expected changes to protein levels for Ccnd2 (left panel) and Amh (right panel).

To define a higher-confidence set of genes affected by Rlim, we also isolated Sertoli cells from *rlim^Sf^*^1^ cKO animals (as well as matched *GFP^Sf^*^1^ animals) for characterization by RNA-seq (**Supplemental Table S2B**). Gene expression changes in *rlim^Amh^* and *rlim^Sf^*^1^ cKO Sertoli cells were strongly correlated (r=0.27, p ∼2*10^-1^^56^; **Supplemental Fig. S2B**), with 124 genes significantly affected in both genetic models (**Figs. 3B, C**); moreover, genes that were significantly affected in only one model typically exhibited similar effects in the other model that did not rise to significance.

We validated Rlim effects on several target genes by q-RT-PCR in additional animals (**Fig. 3D, Supplemental Figs. S2C-D**), and confirmed the expected changes in protein abundance by Western blotting (**Fig. 3E, Supplemental Fig. S2E**). In addition, we found independent support for several Rlim targets in our phosphoproteomics and metabolomics datasets. **First**, we consider the dramatic overexpression of *Ccnd2* (along with significant, but more modest, overexpression of *Ccnd1*) in *rlim* cKO Sertoli cells (**Figs. 3B-D, Supplemental Figs. S2C,E**). D type cyclins play a key role in promoting cell cycle entry from G0; while this is classically thought to occur via phosphorylation of Rb, recent work also highlights a role for cyclin D downregulation in terminal differentiation of ciliated cells, as cyclin D-Cdk4/6 activity antagonizes basal body formation to allow the centrosome to reform to function in mitotic chromosome segregation ^34^. Intriguingly, we find dramatically increased phosphorylation of several cilia proteins – Bbs7, Cfap54, Ndrg1, and Cep170b – in *rlim* cKO Sertoli cells (**Supplemental Figs. S2F-G**), consistent with the derepression of D type cyclins in these cells. **Second**, we find significantly increased levels of various nucleotides in *rlim* cKO Sertoli cells (**Supplemental Fig. S2H**), potentially reflecting the downregulation of *Slc29a1*, which encodes an equilibrative nucleoside transporter, in these cells (**Figs. 3B-D, Supplemental Fig. S2D).**

Taken together, our data reveal a core Rlim-dependent gene regulation program in adult Sertoli cells, with several lines of independent evidence highlighting downstream consequences of specific misregulated genes.

### A key role for Rlim in androgen signaling

How does Rlim control Sertoli cell gene regulation? Given its molecular function as an E3 ubiquitin ligase, we first considered the hypothesis that Rlim might play a role in degrading a key regulatory protein whose loss would drive physiological and regulatory changes observed in our mRNA-seq and other datasets. Such direct degradation targets would be expected to exhibit Rlim-dependent effects on protein abundance in the absence of underlying changes to the relevant mRNAs (**Supplemental Fig. S2A**). Although a handful of such proteins could be identified – Bdh1, Hebp1, Hsbp1, Syap1, Sh3bgrl, Hsf2bp, Sptan1, Gamt, Scrn1, Lgals1, etc. – none of these proteins were obvious candidates to explain the extensive transcriptional changes observed in *rlim* cKO Sertoli cells isolated from adult animals. This suggests either that relevant Rlim effects on protein degradation occur earlier in development, or that Rlim affects Sertoli cell function through some alternative mechanism such as, eg, regulatory monoubiquitination, rather than ubiquitin-dependent protein degradation (see **Discussion**).

Intriguingly, several of the most notable Rlim-impacted genes in adult Sertoli cells – *Amh*, *Ccnd2*, *Ccnd1*, among others – are typically expressed from birth until puberty, when they are downregulated in response to the increase in testosterone levels that accompanies this developmental milestone ^35,36^. This was of particular interest given that Rlim has been shown to directly bind to ERα and support ERα-dependent gene regulation in breast cancer cells ^18^, suggesting the hypothesis that Rlim might also act as a cofactor for androgen receptor (AR)-dependent gene regulation in Sertoli cells.

This hypothesis makes two clear predictions: 1) that *rlim* KO should have minimal effects on Sertoli cell gene regulation prior to puberty, with gene expression changes increasing during and after puberty; and 2) that *rlim* KO should interfere with androgen-induced gene expression changes in isolated Sertoli cells.

To explore the potential role for Rlim in AR-dependent gene regulation, we first set out to characterize gene expression changes in *rlim* cKO Sertoli cells isolated from mice at various ages spanning the onset of puberty – which occurs at roughly ∼3 weeks – generating RNA-seq data from WT and cKO Sertoli cells isolated from postnatal day 12 to postnatal day 35 animals (**Supplemental Table S5**). Focusing first on key target genes, we confirm that *Ccnd2* and *Amh* are normally downregulated starting at 3 weeks of age in wild-type animals, and that *Igfbp7* and *Slc29a1* are upregulated (**Fig. 4A**).

**Figure 4.**
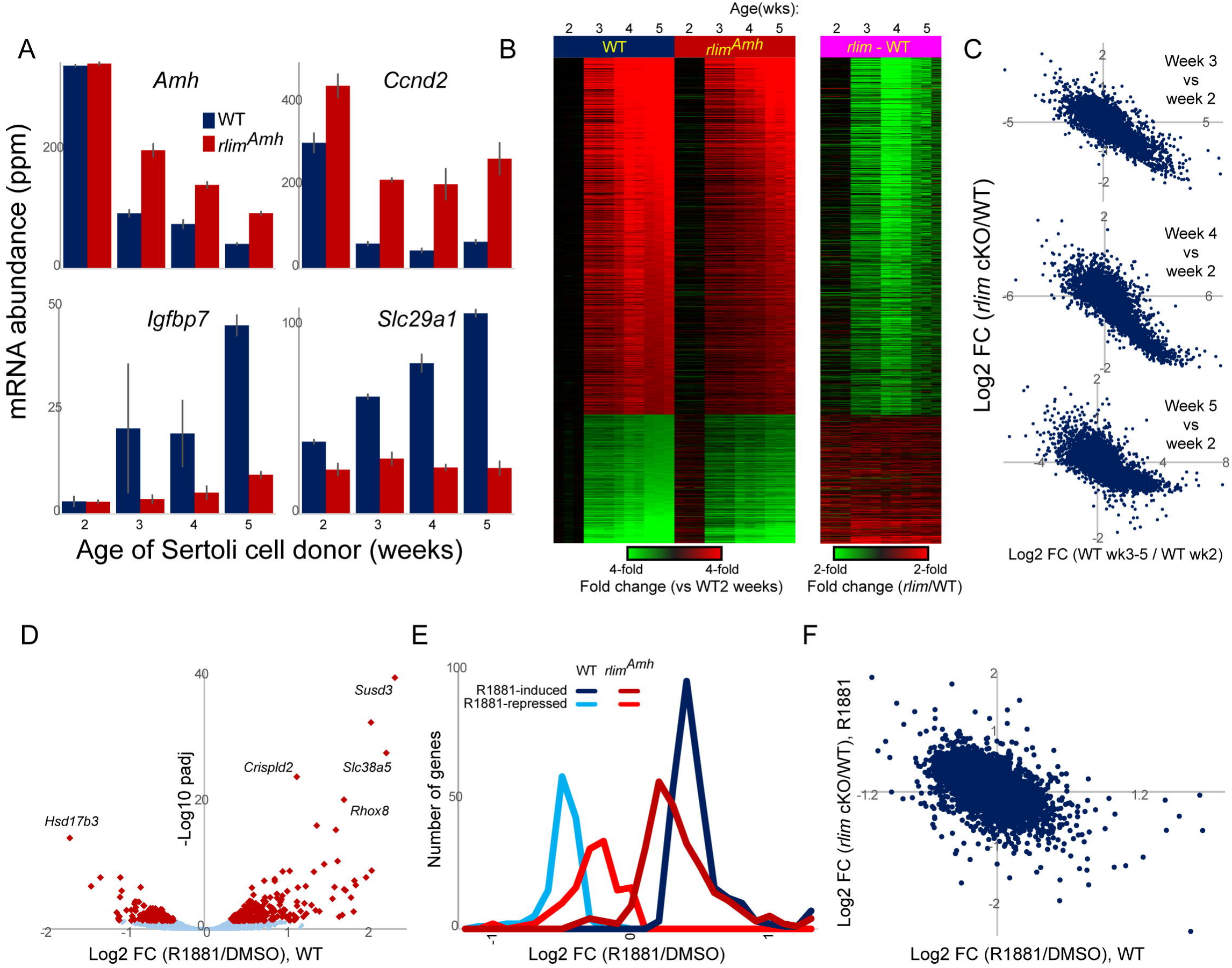
Blunted androgen responses in *rlim* cKO Sertoli cells. A) RNA abundance for several Rlim-dependent genes in Sertoli cells isolated from WT and cKO animals at PND12, 21, 28, or 35. B) Heatmaps for puberty-regulated genes in Sertoli cells, using significantly (p_adj_ < 0.05, Log_2_ FC >1) up- and down-regulated genes between PND12 vs. PND35 wild type animals, sorted by the extent of up/downregulation at PND35. For left and middle panels, data for each individual replicate are normalized to the average expression level for WT PND12. Notable here is a diminished puberty-associated gene expression program observed in *rlim* cKO Sertoli cells. Right panel highlights this finding, showing WT and *rlim* cKO data at each age normalized to median WT data from the same age. C) Scatterplots comparing puberty-associated changes in gene regulation in WT animals (x axis: log2 fold change weeks 3-5/week 2, top to bottom) vs. *rlim* cKO effects on Sertoli cells at the indicated age (y axis: log2 fold change *rlim* cKO/WT at weeks 3/4/5, top to bottom). At all three ages, the significant anticorrelation confirms that puberty-associated gene regulation changes are blunted in the *rlim* cKO. See also **Supplemental Figs. S3A-C**. D) Androgen effects on gene regulation in isolated pre-pubertal (PND18) Sertoli cells. Isolated Sertoli cells were treated with synthetic androgen R1881, or DMSO vehicle control, for 24 hours. Volcano plot shows significant gene regulation changes driven by R1881. E) Histograms of mRNA abundance changes for up- and down-regulated R1881-regulated genes for WT and for the *rlim* cKO. Both upregulated genes and downregulated genes exhibit blunted R1881 responses in *rlim* cKO Sertoli cells. F) Scatterplot shows R1881 effects on gene regulation in WT (x axis) compared to effects of *rlim* cKO on R1881-stimulated Sertoli cells (y axis). Anticorrelation reveals systematic diminution in R1881-driven gene regulation in the absence of Rlim. See also **Supplemental Figs. S3D-F**.

Notably, these changes in gene expression are lost or blunted in the *rlim* cKO background (**Fig. 4A, Supplemental Fig. S3A**), consistent with our hypothesis. More broadly, we characterized puberty-associated changes in Sertoli cell gene regulation and asked how the loss of Rlim affected these gene expression dynamics. In general, we find that loss of Rlim generally dampens the up- or down-regulation of genes during puberty, with typical gene induction/repression blunted by ∼30-40% in the *rlim* cKO (**Fig. 4B**). Indeed, puberty-dependent gene expression changes were globally anticorrelated with *rlim* cKO effects on gene expression levels (**Fig. 4C**), revealing a systematic delay or deficiency in Sertoli cell maturation in the *rlim* cKO. As a final visualization, we focused our analysis on the set of genes significantly impacted by *rlim* cKO in adult (12 week old) animals (**Fig. 3C**), characterizing the effect of *rlim* loss on their dynamics throughout the process of puberty. Overall, genes that were misregulated in *rlim* cKO adults exhibited only modest changes in expression at PND12, with Rlim’s effects becoming more dramatic throughout the course of puberty (**Supplemental Fig. S3B**). Moreover, effects of *rlim* cKO on Sertoli cells at PND12 are strongly correlated with the effects of Sertoli Cell-specific AR knockout previously documented ^37^ at PND10 (**Supplemental Fig. S3C**). Taken together, these data strongly support the hypothesis that androgen-driven Sertoli cell maturation is delayed, or blunted, in the absence of Rlim.

In principle, delayed effects of puberty on Sertoli cells in an intact animal could reflect a wide variety of physiological changes, such as delayed testosterone production by Leydig cells. Although this possibility is unlikely given our use of Sertoli cell-specific *rlim* cKO, we set out to more directly address cell-autonomous roles for Rlim by challenging pre-pubertal (PND18) Sertoli cells with the synthetic androgen R1881 ^38^.

Briefly, we isolated Sertoli cells from WT or *rlim* cKO animals, cultured them for 48 hours as part of the Sertoli cell enrichment process, then subject them to either DMSO or R1881 treatment for 24 hours before harvesting cells for RNA-seq (**Supplemental Table S6**). Although androgen effects were modest in this system –reflecting the well-known deterioration in cell type-specific gene regulation during ex vivo culture of primary cells – we find hundreds of genes up- or down-regulated by R1881 in isolated Sertoli cells (**Fig. 4D**). Remarkably, this androgen-dependent gene expression program was substantially abrogated in *rlim* cKO Sertoli cells (**Figs. 4E-F, Supplemental Figs. S3D-F**). Taken together, these data reveal a central role for Rlim in supporting normal androgen responsiveness in Sertoli cells, providing a molecular explanation for the gene expression and proteomic changes observed in adult Sertoli cells in *rlim* cKO animals.

### Paternal Amh overexpression mimics effects of rlim cKO on F1 metabolism

How do Rlim-driven changes to Sertoli cell physiology impact offspring phenotypes? Surveying the genes misregulated in both *Amh*:*Cre* and *Sf1*:*Cre* cKO lines, we identified *Amh* as a compelling candidate with the potential to signal to the developing germline. *Amh* encodes anti-Mullerian hormone, which is responsible for destruction of the Mullerian, or paramesonephric, duct, thereby preventing the development of female somatic reproductive tissues (oviducts, uterus, and upper vagina). In females, *Amh* is not expressed during fetal or pre-pubertal life (thus allowing the development of the somatic reproductive tissues), but is expressed after puberty by ovarian granulosa cells, where it controls ovarian follicle recruitment ^39^. Intriguingly, overexpression of *Amh* is associated with polycystic ovary syndrome (PCOS), and induction of PCOS by Amh injections has been reported to affect reproductive function and metabolism for 3 generations of offspring ^40^, providing precedent for a role for Amh in mammalian epigenetic inheritance through the *female* germline.

We therefore set out to test whether the *Amh* overexpression observed in *rlim* cKO males might be responsible for programming weight trajectories in F1 offspring. We obtained mice carrying a transgene driving *Amh* overexpression throughout the body (*Amh* OE) ^41^. After mating heterogyzous *Amh* OE animals to control females (**Fig. 5A**), we assayed wild-type offspring for weight gain following HFD challenge, finding that both male and female F1 offspring exhibit significant resistance to weight gain on HFD (**Fig. 5B**). Transgenic *Amh* overexpression is therefore sufficient to partially recapitulate the *rlim* cKO F1 phenotype, positioning *Amh* overexpression as a strong candidate for the molecular change in Sertoli cells responsible for programming metabolic changes in the next generation (see also below).

**Figure 5.**
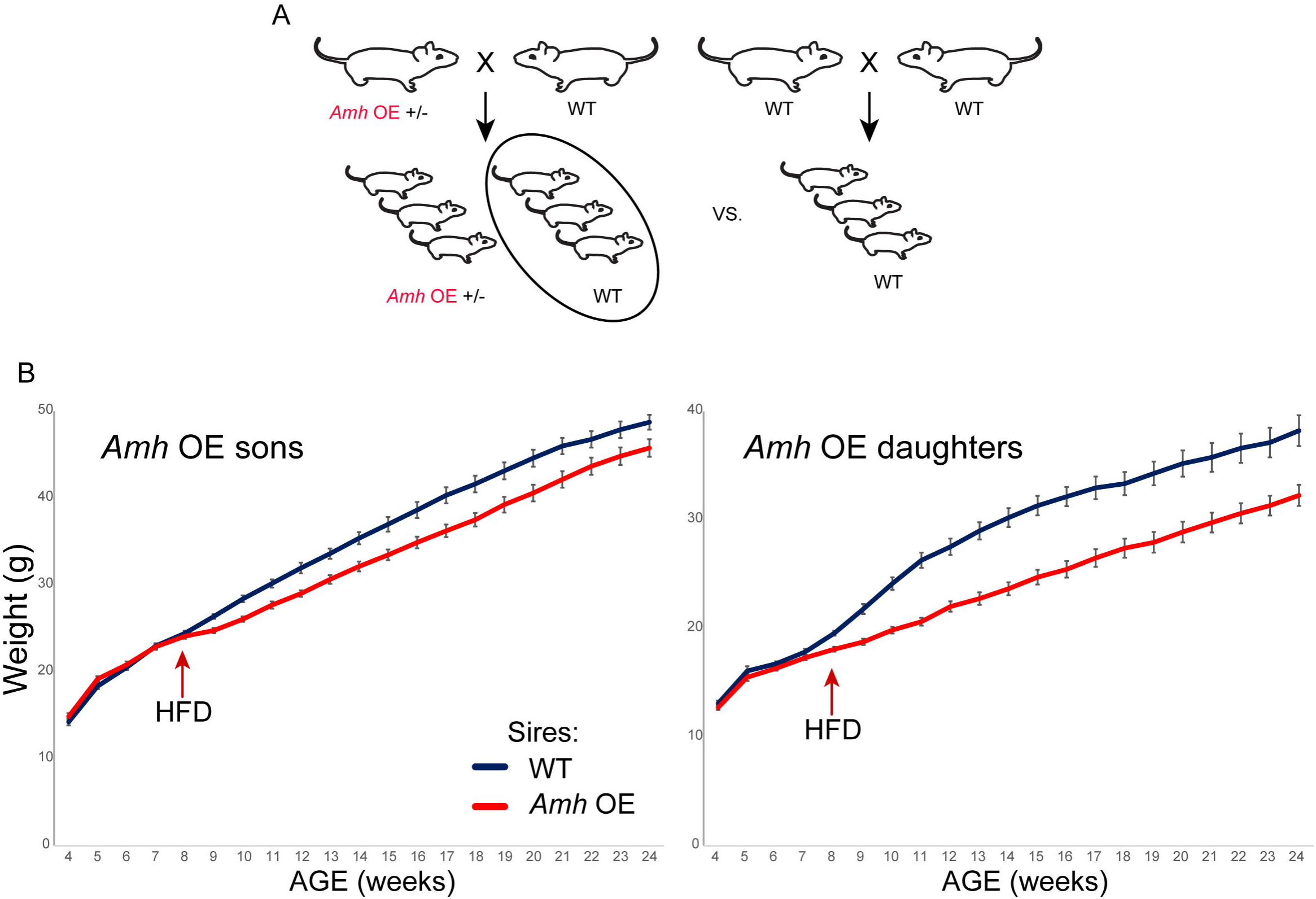
Paternal *Amh* overexpression partially recapitulates *rlim* cKO effects on offspring metabolism. A) Breeding scheme for comparing offspring of *Amh* OE vs. WT sires. B) Weight trajectories for F1s with WT or *Amh* OE sires, as indicated, for male (left panel) and female (right panel) offspring.

### Minimal effects of rlim cKO on cis-acting epigenetic marks in sperm

Having defined a key target of Rlim in Sertoli cells likely to be responsible for modulating the sperm epigenome, we finally set out to explore the mechanistic basis for *rlim* cKO effects on the next generation, characterizing cKO effects on the sperm epigenome. Given that *Amh* overexpression in females has been linked to transgenerational changes to oocyte cytosine methylation patterns ^40^, we first set out to assay changes to the sperm methylome in *rlim* cKO animals via Methyl-seq. We generated high quality triplicate Methyl-seq datasets for cauda epididymal sperm obtained from *rlim^Amh^* cKO animals and matched control *Rlim*:*LoxP* animals. Datasets were highly reproducible, with average correlation between pairs of replicates ∼0.92 (CpG coverage >5), and recapitulated the expected sperm methylation landscape of near-global methylation punctuated by unmethylated CpG islands and hypomethylated *Hox* clusters (**Fig. 6A**, **Supplemental Fig. S4A**). Globally, WT and *rlim* cKO datasets were also highly correlated, with correlations between WT and *rlim* replicates that were indistinguishable from inter-replicate correlations within either genotype (**Fig. 6D**, **Supplemental Fig. S4C**). We identified a small number of significant differentially-methylated regions (DMRs) between WT and *rlim* cKO sperm, typically exhibiting ∼10-30% methylation differences across ∼4-6 CpGs (**Fig. 6D**, **Supplemental Table S7**, **Supplemental Figs. S4F-G**). The majority of DMRs were not located near regulatory sequences, often being found >10 kb away from annotated genes, while the small number of genes associated with nearby DMRs did not have clear relevance to metabolism. Overall, the modest quantitative changes in methylation, and the lack of methylation changes near metabolism-related genes, are unlikely to explain the penetrant changes to weight trajectories observed in *rlim* cKO F1 offspring.

**Figure 6.**
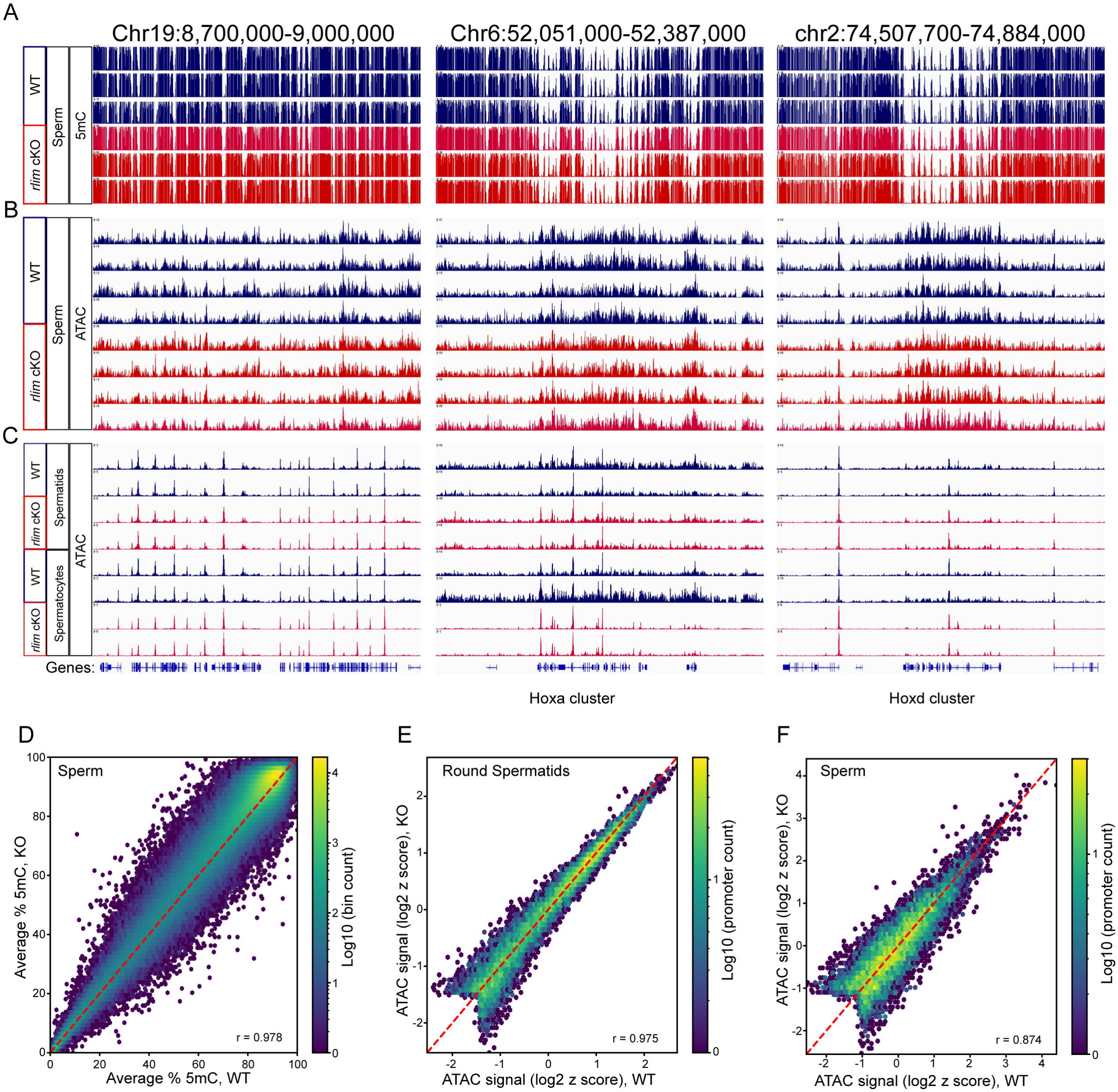
Effects of Sertoli cell *rlim* cKO on the sperm epigenome. A-C) Epigenetic landscapes for germ cell populations obtained from WT (red) or *rlim^Amh^* cKO animals (blue). Genome browser tracks illustrate epigenetic profiles for a typical gene-rich genomic locus (left panels), while middle and right panels show the *HoxC* and *HoxD* clusters. (A) shows cytosine methylation in mature sperm, (B) shows ATAC-seq for mature sperm, while (C) shows ATAC-seq for primary spermatocytes and round spermatids. Data confirm expected features of the sperm epigenomic landscape, including near-global methylation except over CpG islands (**Supplemental Fig. S4A**) and the hypomethylated *Hox* clusters (middle and right panels), along with the typical punctate chromatin accessibility over regulatory elements in spermatocytes and spermatids. In contrast, ATAC-seq profiles in mature spermatozoa exhibit poor signal to noise (B), albeit with a broad but modest increase in accessibility at *Hox* loci; whether this poor signal to noise reflects technical issues in accessing the sperm nucleus with Tn5, or sperm to sperm variation in chromatin packaging, is unclear. D-G) Minimal effects of *rlim* cKO on the cis-acting germline epigenetic landscape. Scatterplots comparing WT and *rlim* cKO samples for sperm 5mC (D), or ATAC-seq for round spermatids (E) and sperm (F). Cytosine methylation levels are averaged over 2 kbp tiles across the genome, while ATAC-seq reads are accumulated for 1 kb surrounding annotated promoters. Overall we find very few significant differentially-methylated or differentially-accessible regions in WT vs cKO comparisons (see **Supplemental Table S7**, **Supplemental Figs. S4C-E**).

We next turned to chromatin packaging in sperm, motivated by several studies demonstrating intergenerational effects driven by genetic perturbations to chromatin regulators ^3–5^. Chromatin accessibility was initially characterized by ATAC-seq in mature spermatozoa which had been cleared of cell-free chromatin contamination ^42^ (**Figs. 6B, E, Supplemental Fig. S4B**), where we identified only seven significant peaks of differential accessibility; similar to the 5mC changes documented above, none of the accessibility changes observed here seem likely to be responsible for F1 metabolic phenotypes (**Supplemental Table S7**). However, ATAC-seq in mature spermatozoa exhibits poor signal-to-noise (**Fig. 6B**) ^42^, reflecting the challenges of accessing the compacted sperm nucleus without perturbing chromatin packaging. We therefore also explored chromatin accessibility in spermatocytes and round spermatids, hoping to identify chromatin changes earlier during spermatogenesis (**Supplemental Table S7**). These data exhibited more typical accessibility landscapes, with strong peaks of accessibility over regulatory elements with high signal to noise (**Figs. 6C, F**), and dynamic changes in chromatin accessibility consistent with relevant gene expression programs during spermatogenesis. Again however, we find few significant effects on chromatin accessibility dynamics in *rlim* cKO germ cells, arguing against sperm genome packaging as the signal responsible for programming offspring metabolism in this system.

### Amh drives increased levels of mitochondrial tRNA fragments in sperm

We finally turned to the sperm small noncoding RNA payload, as small RNAs are central to transgenerational epigenetic inheritance paradigms ^43^, and have been implicated in a wide range of mammalian paternal effects systems ^1^. Cauda epididymal sperm were obtained from *rlim^Amh^* and matched control animals, and washed with somatic cell lysis buffer prior to total RNA extraction. Sequencing of gel-purified 18-40 nt RNAs confirmed the expected features of the sperm sncRNA payload, such as the abundant tRNA halves known to dominate profiles of mammalian sperm sncRNAs (**Supplemental Table S8**).

We identified 527 significantly-misregulated sncRNAs in *rlim^Amh^* males compared to matched controls (**Fig. 7A**), including modest changes to several microRNAs (let-7 family members, miR-92, etc.) which have previously been implicated in paternal effects on offspring metabolism. More strikingly, the overall small RNA profile observed in *rlim* cKO animals was notable for remarkable increases in the levels of pachytene piRNAs ^44^ and of mitochondrial tRNA halves (hereafter described as “mito-tRFs”), accompanied by a global decrease in the levels of small RNAs derived from nuclear-encoded tRNAs (**Figs. 7A-B**). These findings were further confirmed in replicate datasets obtained using additional *rlim^Amh^* cKO animals (n=4 mutants and n=4 matched controls), as well as additional datasets generated using the Illumina Truseq cloning protocol (n=6 mutants and 6 controls) and a pooled sample replicate using OTTR ^45,46^ (**Figs. 7C-D**, **Supplemental Figs. S5A-C**). We were particularly intrigued by this sncRNA profile, as altered mito-tRF levels in sperm have previously been documented in human ^47^ and *Drosophila* ^48^ sperm following high sugar challenge, and in a mouse model of high fat diet challenge ^49^.

**Figure 7.**
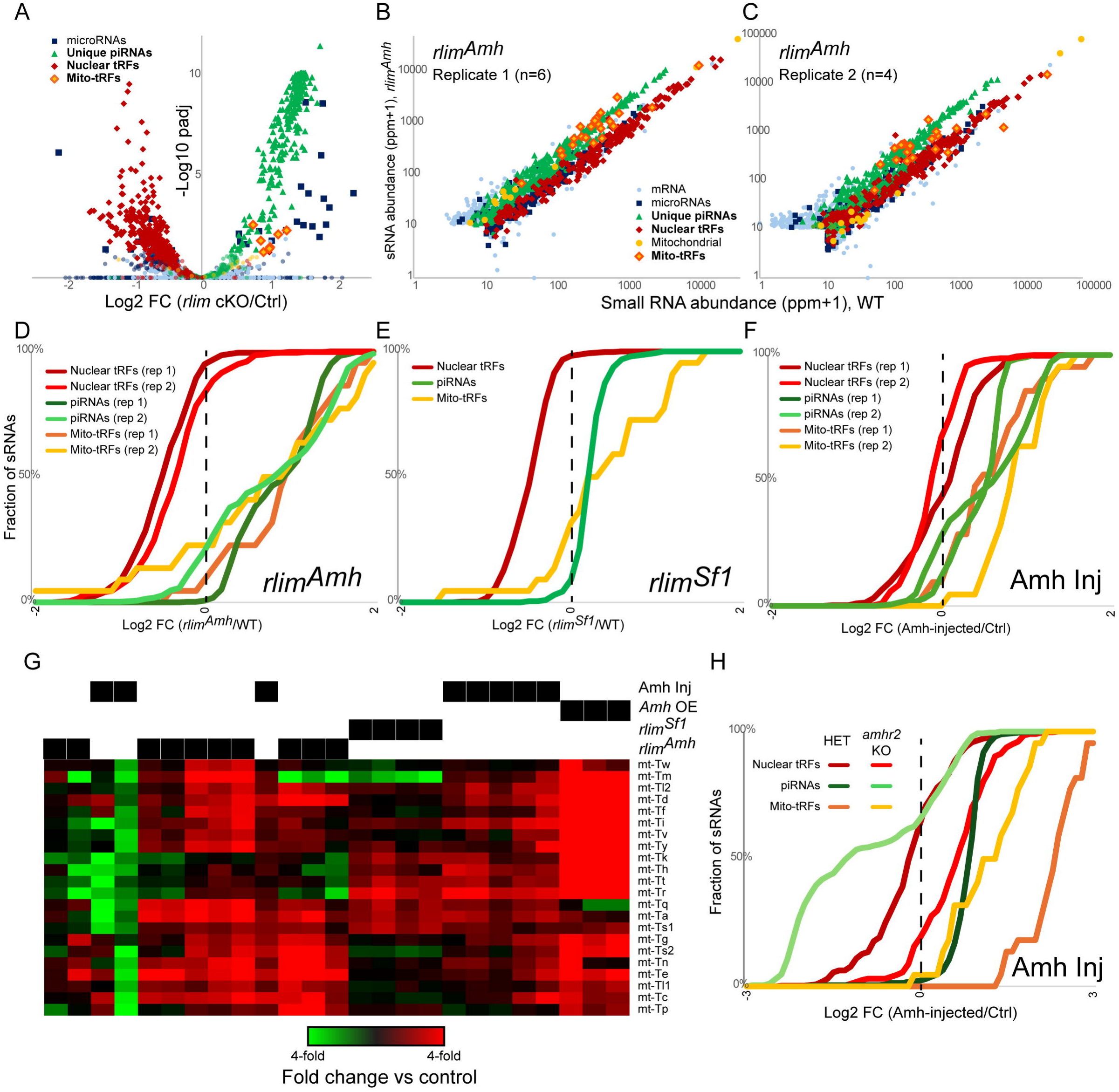
Amh controls levels of mitochondrial tRNA fragments in sperm. A) Small noncoding RNA profiles in cauda epididymal spermatozoa from *rlim^Amh^* cKO males. Volcano plot shows Log_2_ fold change (mutant/WT) on the x axis, plotted against the −Log_10_ adjusted p value on the y axis, with key sncRNA biotypes highlighted. B-C) Scatterplots compare small RNA abundance in sperm isolated from WT (x axis) and *rlim^Amh^* cKO (y axis) males, with different sncRNA biotypes indicated with different colors, for two independent replicate studies. D-F) Cumulative distribution plots showing significant downregulation of nuclear tRNA fragments, and upregulation of mitochondrial tRNA fragments, in *rlim^Amh^* cKO sperm (see also **Supplemental Fig. S5**). G) Four methods of driving increased Amh expression result in a common sncRNA signature in mature sperm. Heatmap shows all significantly-impacted sncRNAs shared across at least two conditions, for *rlim^Amh^* cKO, *rlim^Sf1^* cKO, *Amh* OE transgenics, and WT males injected with recombinant Amh. H) Amh signals through Amhr2 to drive increased mito-tRF levels. CDF plots show effects of Amh injection in *amhr2* +/- heterozygotes, or *amhr2* -/- knockouts, on piRNAs, nuclear tRFs, or mito-tRFs, as indicated. The global downregulation of nuclear tRFs and upregulation of piRNAs are completely lost in *amhr2* KO animals, while mito-tRF upregulation is also significantly diminished albeit with some modest residual Amh-driven upregulation in the mutant.

To confirm and extend our findings, we generated sncRNA profiles for sperm obtained from Sertoli-cell specific *rlim* cKOs using the independent *Sf1*:*Cre* driver. We again observed increased mito-tRF and piRNA levels in this background, further validating this sncRNA profile in the *rlim^Sf^*^1^ cKO system (**Fig. 7E, Supplemental Fig. S5D**). Next, given that *Amh* overexpression was sufficient to drive resistance to weight gain in F1 offspring (**Fig. 5**), we characterized sperm sncRNAs in *Amh* OE animals.

Remarkably, mito-tRFs were also significantly overexpressed in this system (**Supplemental Figs. S5E-F**), strongly supporting the hypothesis that *Amh* overexpression – whether driven by loss of *rlim* in Sertoli cells, or by artificial overexpression from a transgene – is able to control mito-tRF production in sperm. Finally, inspired by the use of recombinant Amh injections in female PCOS models, we injected Amh protein into genetically WT male mice from 4 to 8 weeks of age following the dosing schedule described in Mimouni *et al* ^40^. Here again we find increased levels of piRNAs and mito-tRFs (**Fig. 7F, Supplemental Fig. S5G**), and subsequently showed that recombinant Amh effects on sperm sncRNAs were dependent on its receptor Amhr2 (**Fig. 7G**). Altogether, we observe a remarkably consistent role for Amh in increasing levels of mitochondrial tRNA fragments in sperm (**Fig. 7H**), across four systems: *rlim^Amh^*(n=17), *rlim^Sf^*^1^ (n=4), *Amh* OE (n=4), and Amh-injected WT animals (n=14).

## DISCUSSION

One of the fundamental challenges in the paternal effects literature has been to define the specific cell type(s) responsible for inducing intergenerational effects on progeny. Here, we show definitive genetic evidence for a key role for Sertoli cells in programming metabolic phenotypes in F1 offspring. Deletion of the E3 ubiquitin ligase Rlim using two distinct Cre drivers was sufficient to direct substantial resistance to high fat diet-induced weight gain in offspring. This effect is likely mediated via overexpression of *Amh* in *rlim* cKO Sertoli cells, as 1) transgenic overexpression of *Amh* in fathers was able to recapitulate the F1 phenotype, and 2) *Amh* overexpression, or injecting recombinant Amh, was sufficient to recapitulate the dramatic small RNA changes observed in the *rlim* cKO models. Together, these findings outline a pathway by which hormone signaling by Sertoli cells controls the sperm epigenome and thereby programs metabolic outcomes in offspring. This model raises several questions for future investigation.

### Control of Amh production by the Rlim E3 ubiquitin ligase

How does Rlim control Amh production in Sertoli cells? Sertoli cell biology is dramatically altered during puberty, as aggregates of spermatogonia and Sertoli cells reorganize into seminiferous tubules, and Sertoli cells exit the cell cycle and become ciliated. These testosterone-driven morphological changes are accompanied by substantial gene expression changes, most notably including downregulation of D-type cyclins and of *Amh*. As *Ccnd2* and *Amh* are two of the most notable upregulated genes in *rlim* cKO Sertoli cells, we tested the hypothesis that *rlim* cKO cells are resistant to testosterone signaling, confirming 1) that few gene expression changes are observed in *rlim* cKO Sertoli cells isolated from prepubertal males prior to testosterone exposure (**Fig. 4B, Supplemental Fig. S3B**), 2) that *rlim* effects on Sertoli cell gene regulation are highly-correlated with previous measurements ^37^ of the impact of Androgen Receptor deletion in Sertoli cells (**Supplemental Fig. S3C**), and 3) that isolated *rlim* cKO Sertoli cells exhibit blunted responses to in vitro treatment with the synthetic androgen R1881 (**Figs. 4D-F**).

How does Rlim support AR-driven gene regulation? As an E3 ubiquitin ligase, the simplest hypothesis would be that Rlim directs degradation of key proteins that interfere with AR responsiveness. However, our Sertoli cell proteomics data do not nominate any good candidates for Rlim-targeted proteins involved in AR-mediated gene regulation, although it remains plausible that some apparent degradation targets (Bdh1, etc.) might play unanticipated roles in androgen signaling. Alternatively, given that Rlim binds directly to nuclear receptors including ERα, and regulates ERα transcriptional activity in breast cancer cells ^18^, Rlim could act more directly as a coactivator/corepressor for AR, or indirectly by displacing or otherwise affecting the AR-modulating activity of the related ubiquitin ligase Rnf6 ^50^. Such activity could in principle be independent of Rlim’s function in ubiquitination, although given the widespread roles for regulatory monoubiquitination – particularly of the core histone proteins – in gene regulation, Rlim could potentially act via chromatin ubiquitination at AR target genes. This will be a key mechanistic question for future efforts.

### A possible role for Amh in environmental exposure paternal effects systems

Our data provide clear genetic evidence that Rlim activity in Sertoli cells, and Amh production, can modulate metabolic phenotypes in the next generation. A central question for future efforts will be to determine whether this Rlim-Amh axis is under environmental control, as the *genetic* system here would then provide a potential molecular mechanism explaining paternal *exposure* systems. Rlim phosphorylation has been shown to control its nuclear-cytoplasmic shuttling ^51,52^, suggesting that Akt ^52^ or Srpk ^53^ signaling in Sertoli cells could control Rlim activity in response to environmental signals and thereby link paternal exposures to offspring metabolism.

Alternatively, the key role for Amh in this system highlights the more expansive possibility that signaling pathways that affect Amh alone, *whether or not they affect Rlim activity*, could thereby control offspring metabolism. For instance, testosterone normally drives repression of *Amh* at puberty; testosterone levels are affected by factors ranging from endocrine disruptors to obesity, many of which have been well-established as drivers of paternal effects on offspring health and disease ^1^. Could high fat diet effects on offspring metabolism, in some systems, be mediated by compromised repression of Amh production by Sertoli cells? This would depend on the timing of the paternal dietary challenge, as well as the durability of the *Amh*-silenced state that is established during puberty. In other words, it is certainly plausible that exposures that impact testosterone levels during early puberty (eg 3 weeks in mouse) could impair *Amh* repression at this key stage, but questions remain as to whether Amh production continues to respond to AR signaling later in life once *Amh* repression has been established. Would obesity or exposure to endocrine disruption in adulthood release *Amh* from silencing? It will be of great interest in future studies to 1) determine whether any established paternal exposure paradigms are associated with altered Amh levels, 2) test whether these intergenerational effects require Amh signaling, and 3) define the dynamic features of *Amh* responsiveness to environmental exposures from puberty to adulthood.

### How does Amh control mitochondrial tRNA fragment production?

Turning to the striking small RNA profile, we document consistently increased levels of piRNAs and mito-tRFs, and decreased levels of tRFs, across four distinct systems for overexpression of Amh (**Fig. 7**). As noted above, pioneering studies from the Ost lab linked sugar consumption to altered sperm production of mito-tRFs in humans and in flies ^47,48^; Tomar *et al* subsequently identified increased mito-tRFs, coupled with a decrease in nuclear tRFs, in a mouse model of high fat diet challenge ^49^. In our hands, in four systems for Amh overexpression we find a highly similar profile, albeit also accompanied by increased levels of pachytene piRNAs.

In principle, increased mito-tRF levels could arise via four mechanisms: 1) increased levels of mitochondria in sperm; 2) increased production – transcription or stability – of mitochondrial tRNAs; 3) increased processing of mitochondrial tRNAs, or stability of mito-tRFs; 4) shipping of mito-tRFs produced in other tissues to sperm. At present, our data cannot distinguish these hypotheses. For instance, given the well-known association of piRNA processing with mitochondria and the enrichment for piRNAs in the mature sperm midpiece and tail ^54^, the increased piRNA levels observed here would be consistent with increased mitochondria number in mature sperm. Tests of this hypothesis gave conflicting results: we document increased levels of mitochondrial DNA in *rlim* cKO cauda sperm (**Supplemental Figs. S6A-D**), but proteomic surveys and targeted Western blots revealed no evidence for increased mitochondrial protein levels or mitochondrial numbers (**Supplemental Figs. S6E-I**). These data thus do not support the idea that *rlim* cKO sperm simply carry more mitochondria, although this leaves the basis for the increased levels of piRNAs (**Fig. 7**) and increased mitochondrial DNA levels (**Supplemental Figs. S6C-D**) in *rlim* cKO sperm unexplained.

Future studies will be required to define how Amh signaling is responsible for controlling the sperm sncRNA payload. Although Amhr2 is predominantly expressed in the Mullerian duct, this receptor is expressed at lower levels in other locations (mast cells, etc.), as well as at low levels during late spermatogenesis. To explore the potential role for Amh signaling in developing sperm and in the epididymis, we carried out preliminary mRNA-seq in primary spermatocytes, round spermatids, and caput and cauda epididymis. Although we did observe extensive changes in gene regulation during spermatogenesis in *rlim^Amh^* males, there was minimal overlap between changes observed in *rlim^Amh^* and in *Amh* OE animals, with the notable exception that early round spermatids in both genotypes showed indirect evidence of a difference in cell size (**Supplemental Fig. S7**). How this would impact the production or retention of mito-tRFs is unclear. Future efforts will be needed to rigorously define the tissue responsible for Amh-driven changes to sperm molecular contents.

### Functions for mitochondria or mitochondrial RNAs in the early embryo

Finally, our findings raise the question of what regulatory consequences might follow from sperm delivery of mitochondrial tRNA fragments, or possibly other components of the mitochondrion, during fertilization. It is beyond the scope of this study to attempt to define the functions of sperm mitochondria in the early embryo; we simply note several considerations here for future efforts. **First**, most importantly, we emphasize that we have not yet established that mitochondria, or mitochondrial RNAs, are causal in the paternal control of metabolism documented here. **Second**, even if mitochondria prove to be responsible for programming offspring metabolism, it is unclear whether mitochondrial RNA species will prove the relevant factor in inducing eventual metabolic phenotypes, or whether some other class of molecules – mitochondrial proteins, metabolites, etc. – could be causal. Tomar *et al* previously suggested that sperm mito-tRFs can modulate embryonic mitochondrial function, although it is unclear how mitochondrial transcripts were captured using a PolyA-dependent sequencing protocol in that study; regardless, it will be important to revisit this concept in our system. Further downstream, we seek in future studies to answer the question of how early changes in the preimplantation embryo drive eventual resistance to HFD-induced weight gain in adult animals.

## ACKNOWLEDGEMENTS

We thank William Walker for generous gift of the *Amh*:Cre driver mouse line. Work was funded by NIHR35145263 (IB, FW, PM), R01AG073238 (QY and PM), and R01HD117823 (OR and FYS).

## AUTHOR CONTRIBUTIONS

Mouse husbandry and genetics, weight trajectories, and Sertoli cell and bulk tissue isolation were carried out by FW. mRNA-seq, Methyl-seq, ATAC-seq, and most sncRNA-seq experiments and data analysis were performed by QY. Sertoli cell culture and analyses in **Fig. 4**, and Sertoli cell metabolomics, were performed by PM. Amh injections, testicular germ cell isolation, additional sncRNA-seq, and analysis of mitochondria levels were carried out by FS. Mass spectrometry was performed by RJE, UU, and MK. Genomic data analyses were carried out by QY and OJR. FW, OJR, and IB were responsible for project conception, experimental design and interpretation. Manuscript was written by OJR and IB with input from all authors.

## MATERIALS AND METHODS

### Mice and generation of animals and in vivo experiments

Mice were bred and generally maintained in a C57BL/6 background, whenever possible. *rlim* germline KO, *Rlim fl/fl*, and mice with a *Sox2* Cre-mediated *rlim* cKO have been described ^19–21^.

Transgenic mouse lines purchased from The Jackson laboratory were: Sox2-Cre (JAX #008454), Sf1-Cre (JAX #012462); Nestin-Cre (JAX #003771); Ngn3-Cre (JAX #005667, kindly provided by A.Leiter); fl-Stop-fl EGFP (JAX #024750). Amh-Cre mice (kind gift of W. Walker) and *Amh* OE have been described in ^55^ and ^41^, respectively. Mice were housed in the animal facility of UMass Chan Medical School in a room set at ∼21°C with food and water available ad libitum under a daily 12h light/dark cycle (7am-7pm / 7pm-7am). Mice were fed normal a chow diet (ND) or high-fat-diet (HFD), 60% Calories from fat, Bio-Serv, S3282, as indicated. For elucidating the weight profiles, animals were weighed on a weekly basis. The body composition (lean vs fat mass) of live mice was determined using 1H-MRS (Echo Medical System; Mouse Metabolic Phenotyping Center at the University of Massachusetts Chan Medical School). All mice were utilized according to NIH guidelines and those established by the UMMS Institute of Animal Care and Usage Committee (IACUC).

#### Amh injection

Amh injections were performed at age of 4 weeks. The animals were injected 25 ng/g bw of recombinant Amh protein (R&D Systems, Cat#1737-MS-10) intraperitoneally (IP) 3 times a week for 4 weeks. PBS was used as a vehicle control. Total volume of 200 μl was injected for each mouse.

#### Isolation of testicular germ cell populations

For each isolation, two testes were acquired from one knockout/littermate control mouse at 12-16 weeks of age. Cell suspension was prepared by incubating the testes without their tunica albuginea in 5 ml elutriation buffer (100 mM NaCl, 45 mM KCl, 6 mM Na2HPO4, 0.6 mM KH2PO4, 0.23% Sodium DL-Lactate, 0.1% Glucose, 0.1% BSA, 0.011% Sodium Pyruvate, 1.2 mM MgSO4 and 1.2 mM CaCl2) containing 25 μg/ml liberase TM (Roche Diagnostics GmbH) for 30 min at 37 °C with gentle agitation every 5 min. The cell suspension was mixed by pipetting 20 times with a 10-ml plastic pipette. After homogenization by pipetting 10 times through a P1000 pipette, the single cell suspension was filtered twice through a 40-μm cell strainer (Fisher Scientific) on ice and centrifuged at 1500 rpm at 4 °C for 10 min, and then the pellet was resuspended with 20 ml elutriation buffer.

Separation of testis cell populations was performed by centrifugal elutriation using a JE-5.0 elutriation system and a 4-ml standard elutriation chamber (Beckman Coulter). The assembly of the system followed the manufacturer’s instruction. The precise elutriation conditions are as follows: Fractions 1-3 were run at 3000 rpm and fractions 4-5 at 2000 rpm. The flow rate was 14, 18, 31, 23, and 40 ml/min for fractions 1-5, respectively. During elutriation, the elutriation chamber was maintained at 4 °C and the cells were collected into 50-ml conical polypropylene tubes that were packed in ice. The total volume of each fraction was 200 ml, 150 ml, 150 ml, 150 ml, and 200 ml, respectively. Cells in tubes of fractions 3 and 5 were pelleted by centrifugation at 1500 rpm at 4 °C for 10 min. All pellets from the same fraction were combined and resuspended in 200 µl of elutriation buffer.

Percoll (Sigma-Aldrich) gradient (23-35%) was prepared by using a Gradient Master 108 (Biocomp) following standard program: S1/1, 2:26 (time), 82.0 (angle), 13 (rpm). After loading the cell suspension, centrifugation was carried out with SW40Ti Rotor (Beckman Coulter) at 11,000 rpm at 4 °C for 15 min. The cells were then collected in 15ml conical polypropylene tubes and pelleted by centrifugation at 1500 rpm at 4 °C for 15 min. The cell pellets were stored at −80 °C and ready for DNA extraction. Based on cell morphology, Fraction 5 was determined to correspond to primary spermatocytes, with fraction 3 being round spermatids, respectively.

#### Isolation of epididymal sperm populations

Cauda epididymis was briefly dissected in PBS to remove fat tissues. Cauda tissues were transferred to Donners medium and sperm were released by several cuts and gentle squeeze of the cauda tissues. The cauda was discarded, and medium was transferred to a 1.5 mL tube at 37°C for 1hr. Next, the upper ∼1 mL medium was recovered and filtered through a 40 μm strainer. Sperm were pelleted, washed with PBS, and resuspend and incubated in somatic lysis buffer (0.01% SDS, 0.005% Triton X-100) for 10 min on ice. Purified sperm were washed with PBS and subjected to downstream treatment.

#### Sertoli cell isolation

Sertoli cells were isolated from *Amh*:Cre *LoxP*-GFP animals (with or without *rlim* KO) as previously described ^56^ with minor modifications. Briefly, the testes were collected, and the tunica albuginea was removed. The seminiferous tubules were subjected to sequential enzymatic digestion steps to remove interstitial, peritubular and germ cells. The tubules were first incubated in the Dulbecco’s Modified Eagle Medium Nutrient Mixture F-12 (DMEM/F12: Cat # 11330057, Gibco/Thermo) supplemented with Bacitracin, amphotericin, gentamycin (isolation medium), 0.5 mg/mL collagenase type I (Cat # C0130 ,Millipore-Sigma) and 50 μg/mL DNase I (Cat # DN25,Millipore-Sigma) at 35°C with gentle agitation at 150 revolutions per minute to disperse interstitial cells. The tubules were allowed to sediment, the supernatant was removed, and the tubules were washed with isolation medium. The tubules were further treated with isolation medium containing 1M glycine (Cat # 1610724, BioRad) and 2 mM EDTA (Cat # AM9260G, Invitrogen) to remove the myoid and Leydig cells by following the above-described sediment and washing steps. A subsequent digestion in medium containing 0.5 mg/mL trypsin (Cat # T8003, Millipore-Sigma) was carried out for 15 minutes, followed by the addition of 0.5 mg/mL soybean trypsin inhibitor (SBTI) (Cat # T9128, Millipore-Sigma). Cells were pelleted and washed with the isolation medium twice at 800g for 3 min. In the final enzymatic digestion step, the seminiferous tubules were incubated for 30 minutes with constant agitation at 35°C in isolation medium supplemented with 2 mg/mL hyaluronidase (Cat # H3506-1G, Millipore-Sigma), 1 mg/mL collagenase, 50 μg/mL DNase I and 0.1 mg/mL SBTI. The cells were pelleted at 800g and washed thrice with the isolation medium. The pellet was resuspended in 1 ml of the isolation medium and filtered through a 100 μm cell strainer (Cat # CLS431752, Millipore Sigma). The loose cells were centrifuged at 200g for 10 min, and the resulting pellet was resuspended in isolation medium supplemented with 1% FBS. At the end, GFP+ Sertoli cells were sorted on a FACS Aria cell sorter (BD Biosciences).

### Androgen treatment in primary Sertoli cell cultures

Postnatal day 18 Sertoli cells were isolated from *rlim^Amh^* cKO and their matched control *Rlim*:LoxP mice by following the Sertoli cells enrichment protocol briefly described in Sertoli cell isolation section. Enriched Sertoli cells were cultured in the Sertoli cell culture medium (isolation medium supplemented with 1X insulin selenium transferrin (Cat # 41400045, Gibco) + 2.5 ng/mL epidermal growth factor (Cat # PHG0311L). After 24 hours of culture, loose germ cells were washed off by gently swirling the plate and the medium was replaced with fresh medium. The washing step was repeated one more time after another 24 hours. On the third day of culture, 50nM of R1881 (Cat # R0908, Millipore Sigma) was added to the androgen treatment sample wells and an equal volume of DMSO (Cat # D4540, Millipore Sigma) was added to the control wells. After 24 hours of treatment, the cells were washed with 1X DPBS and harvested for RNA isolation.

### Polar metabolite extraction and analysis from Sertoli cells

An equal number of Sertoli cells was sorted in ice-cold 100% methanol containing an internal standard mix (metabolite extraction medium). Standard experimental blanks such as sheath fluid blank (5 g/L NaCl) in metabolite extraction medium and extraction blank (only metabolite extraction medium) were used. Samples were vortexed at 4°C for 10 minutes, followed by centrifugation at the maximum speed at 4°C for 10 minutes. The supernatant was transferred to a new 1.5 ml tube and dried using speedvac concentrator. The dried extract was re-suspended in one-tenth volume of HPLC-grade water immediately prior to the LC-MS run. The suspension was vortexed again for 10 minutes at 4°C and spun down at the maximum speed at 4°C for 10 mins. The supernatant was transferred to LC-MS vials, capped, and placed in an autosampler. Polar metabolite measurements were performed by metabolomics core at UMass Chan medical school. Peak area ratios were used to calculate foldchange and p-values for comparison across experimental groups (*rlim^Amh^* cKO vs WT).

#### Smartseq3 RNA library prep

RNA seq libraries were generated using Smartseq3 as previously described by ^57^. In case of sorted cells, approx. 1000-10k cells, and in case of tissue samples, 50 ng of total RNA was used as input for library preparation. Sorted cells were resuspended in 1X TCL buffer (Cat # 1070498, Qiagen) supplemented with 1% β-ME (Cat # 21985023, Thermofisher), followed by incubation at room temperature for 20 mins. To enrich RNA from the lysate, 2.2X RNA XP beads (Cat # A63987,Beckman coulter) were used to capture RNA, followed by washing in 80% ethanol and resuspension in smartseq3 lysis buffer (5% PEG (Cat # 101443-486,VWR ), 0.1% Triton X 100 (Cat # X100, Millipore Sigma), 0.53U/ul RNA inhibitor (Cat # 2313A, Takara), 0.5 μM oligodT30VN (5’-Biosg/ACGAGCATCAGCAGCATACGATTTTTTTTTTTTTTTTTTTTTTTTTTTTTTVN-3’, IDT) and 2 mM dNTPs (Cat # N0447S, NEB)). RNA containing beads were incubated at 72°C for 10 mins to denature RNA and immediately sample tubes were placed on ice. 2 μl of reverse transcription mix containing 25 mM Tris-HCl pH 8.3 (Cat # 40121113-2, Bio world), 30mM NaCl (Cat # AM9760G, Invitrogen), 2.5 mM MgCl2 (Cat # AM9530G, Invitrogen), 1 mM GTP (Cat # R0461, Thermo fisher), 8 mM DTT (Cat # P2325, Thermofisher), 0.9 U/μl RRI (Cat # 2313A, Takara), 2 μM TSO (5′-biotin-AGAGACAGATTGCGCAATGNNNNNNNNrGrGrG-3′; IDT), 2U/μl Maxima H-minus RT enzyme (Cat # EP0751, Thermo Scientific) was added and samples were incubated at 42℃ for 90 min (50℃ 2 min, 42℃ 2 min) X 10 cycles, 85℃ 5min; 4℃ hold (lid=85 ℃). Pre-amplification of cDNA was performed using 1X KAPA HiFi ready mix (Cat # 50-196-5299 Roche Diagnostics), 0.5 μM smartseq3 FP (5′-TCGTCGGCAGCGTCAGATGTGTATAAGAGACAGATTGCGCAATG-3′; IDT) and 0.1 µM smartseq3 RP (5′-ACGAGCATCAGCAGCATACGA-3′; IDT). PCR was cycled as follows, denaturation at 98 ℃ 3 min; n cycles (98 ℃ for 20s, 65 ℃ for 30s, 72 ℃ for 4 min); 72 ℃ for 5 min; and 4 ℃ hold. The number of cycles were optimized for the number of sorted cells and 50-100 ng RNA as input. cDNA was purified using 0.8X SPRI beads (Cat # B23317, Beckman Coulter). cDNA quality was determined using high sensitivity DNA bioanalyzer chip. High quality 0.5 ng of cDNA was used as input to prepare libraries using the Nextera XT DNA library prep kit (Cat # FC-131-1096).

#### Analysis of Smart-seq3 sequencing data

Raw FASTQ files were processed by separating the reads into two categories: 5′ end UMI-containing reads and internal reads, based on the presence of an 11-bp tag sequence (ATTGCGCAATG). For the 5′ end reads, UMI sequences were extracted using UMI-tools, followed by alignment using STAR. Only uniquely mapped reads were retained, and PCR duplicates were removed using UMI-tools. For internal reads, alignment was also performed with STAR, and PCR duplicates were removed using Picard (version 2.8.0) (https://broadinstitute.github.io/picard/). The resulting BAM files from the 5′ end and internal read alignments were subsequently merged. Quantification of read counts was conducted using FeatureCounts. Differentially expressed genes were identified using DESeq2, with significance defined by an adjusted p-value (Benjamini-Hochberg correction) of <0.05 and an absolute log2 fold change greater than 1.

#### *Quantitative proteomics of mouse tissue by TMTpro 18-plex SPS-MS3 on an* Orbitrap Fusion Lumos

Tissue samples were processed using the whole-proteome workflow described in ^58^. Tissue was homogenized in 50 mM Tris, pH 7.4, containing 150 mM NaCl and 2% SDS. Proteins were reduced with 5 mM dithiothreitol (DTT) and alkylated with 15 mM iodoacetamide for 30min in the dark. Alkylation was quenched by adding DTT to a final concentration of 50 mM. Proteins were precipitated with methanol/chloroform and resuspended in 1 M urea, 200 mM EPPS, pH 8.5, and 2% acetonitrile. Proteins were digested with endoproteinase LysC (Wako) at an enzyme-to-protein ratio of 1:75 (w/w) for 3h at room temperature, followed by trypsin (Promega) at 1:100 (w/w) overnight at 37 °C. Approximately 60 µg of peptides per sample was labeled with TMTpro 18-plex reagents (Thermo Fisher Scientific). Aliquots of the labeling reactions were analyzed by LC-MS/MS to assess labeling efficiency and relative peptide abundance across channels. Reactions were quenched with hydroxylamine and pooled. The pooled peptides were desalted by C18 reversed-phase chromatography and separated by high-pH reversed-phase HPLC on an Agilent system. Ninety-six fractions were collected and concatenated into 24 fractions for LC-MS/MS analysis.

Each fraction was analyzed on an EASY-nLC 1200 coupled to an Orbitrap Fusion Lumos Tribrid mass spectrometer (Thermo Fisher Scientific). Peptides were separated over a 4h acidic acetonitrile gradient on a 35 cm × 75 µm inner-diameter column packed with 2.6 µm Accucore C18 resin. Full MS1 spectra were acquired in the Orbitrap over m/z 400–1,400 at a resolving power of 120,000. Precursors were isolated with a 0.4 m/z window and fragmented by collision-induced dissociation at a normalized collision energy of 35%. The maximum MS2 ion injection time was 450 ms. For synchronous precursor selection MS3 (SPS-MS3), multiple MS2 fragment ions were co-isolated and fragmented by higher-energy collisional dissociation (HCD). MS3 spectra were acquired in the Orbitrap at a resolving power of 50,000 at m/z 200 with a maximum ion injection time of 600 ms.

Raw files were converted to mzXML, and MS2 spectra were searched with SEQUEST (v.28, rev. 12) against the UniProt Mus musculus proteome supplemented with common contaminants and reversed sequences. Searches specified trypsin specificity, up to two missed cleavages, a precursor mass tolerance of 20 ppm, and a fragment-ion tolerance of 0.9 Da. TMTpro labeling of peptide N termini and lysine residues (+304.2071 Da) and carbamidomethylation of cysteine (+57.0215 Da) were specified as static modifications. Methionine oxidation (+15.9949 Da) was included as a variable modification. Precursor masses were recalibrated after the initial search, and spectra were searched again. Peptide-spectrum matches (PSMs) were filtered by linear discriminant analysis to a target-decoy false discovery rate (FDR) of 1%, and proteins were filtered to a protein-level FDR of 1%. TMTpro reporter-ion signal-to-noise ratios were extracted from the MS3 spectra and summed by protein for each channel. Quantification required an MS2 precursor isolation specificity >0.70 and a summed reporter-ion signal-to-noise ratio >200 across all 18 channels.

#### *Quantitative proteomics of mouse sperm by TMTpro 18-plex FAIMS-MS2 on an* Orbitrap Ascend

Mouse sperm were lysed in 6 M guanidine hydrochloride. Proteins were reduced with 5 mM DTT and alkylated with 15 mM iodoacetamide for 30 min in the dark. Alkylation was quenched by adding DTT to a final concentration of 50 mM. Proteins were captured on carboxylate-modified paramagnetic beads using single-pot, solid-phase-enhanced sample preparation (SP3). After washing, bead-bound proteins were digested sequentially with LysC and trypsin. Peptides from each sample were labeled with a separate TMTpro 18-plex reagent (Thermo Fisher Scientific). The labeling reactions were quenched with hydroxylamine and pooled. The pooled peptides were desalted by C18 reversed-phase chromatography and fractionated by high-pH reversed-phase HPLC on an Agilent 1260 Infinity II system to yield 24 fractions for LC-MS/MS analysis. Each fraction was separated over a 3h reversed-phase gradient on a Vanquish Neo nano-UHPLC system coupled to an Orbitrap Ascend Tribrid mass spectrometer (Thermo Fisher Scientific). Data were acquired by high-field asymmetric waveform ion mobility spectrometry (FAIMS) with compensation voltages of −40, −55, −70, and −85 V. Full MS1 spectra were acquired in the Orbitrap with the resolution set to 120,000 at m/z 200. Selected precursors were fragmented by HCD, and MS2 spectra were acquired in the Orbitrap at a resolving power of 30,000 with TurboTMT enabled and a maximum ion injection time of 59 ms. The same MS2 spectra were used for peptide identification and TMTpro reporter-ion quantification.

Raw files were converted to mzXML with correction of monoisotopic precursor assignments. MS2 spectra were searched with Comet against the UniProt Mus musculus reference proteome supplemented with common contaminants and reversed sequences. Searches specified trypsin specificity, up to two missed cleavages, precursor charge states of 2–6, a precursor mass tolerance of 20 ppm, and a fragment-ion tolerance of 0.02 Da. TMTpro labeling of peptide N termini and lysine residues (+304.2071 Da) and carbamidomethylation of cysteine (+57.0215 Da) were specified as static modifications. Methionine oxidation (+15.9949 Da) was included as a variable modification. PSMs were filtered by linear discriminant analysis to a target-decoy FDR of 1%. Proteins were assembled according to parsimony and filtered to a protein-level FDR of 1%. TMTpro reporter-ion signal-to-noise ratios were extracted from MS2 spectra and corrected for isotopic impurities using the manufacturer’s correction factors. Quantification required a precursor isolation specificity >0.70 and a summed reporter-ion signal-to-noise ratio >200 across all 18 channels. Reporter-ion signals from qualifying PSMs were summed by protein for each channel and normalized for differences in sample loading.

#### q-RT-PCR, Western blot and immunofluorescence

q-RT-PCR was performed on an independent set of Sertoli cells for validation of interesting targets identified from Sertoli cell mRNA seq dataset. Testicular lysates from *Amh*:Cre *LoxP*-GFP animals (with or without *rlim* KO) were used for following the *Amh* expression trajectory at puberty. Briefly, total RNA was prepared using the Trizol method and cDNA was synthesized using the High-capacity cDNA reverse transcription kit (cat# 4368814, Applied Biosystems) according to the manufacturer’s instructions. For each q-RT-PCR reaction, total 20 ng of cDNA was used as template with SYBR green universal PCR master mix (cat # 4309155, Applied Biosystems) and real time amplification and fluorescent detection were performed using Quant studio 3 Real time PCR system (Applied Biosystems). Actin was used as a reference for normalization and comparisons were made using the comparative Ct method.

List of oligonucleotides:

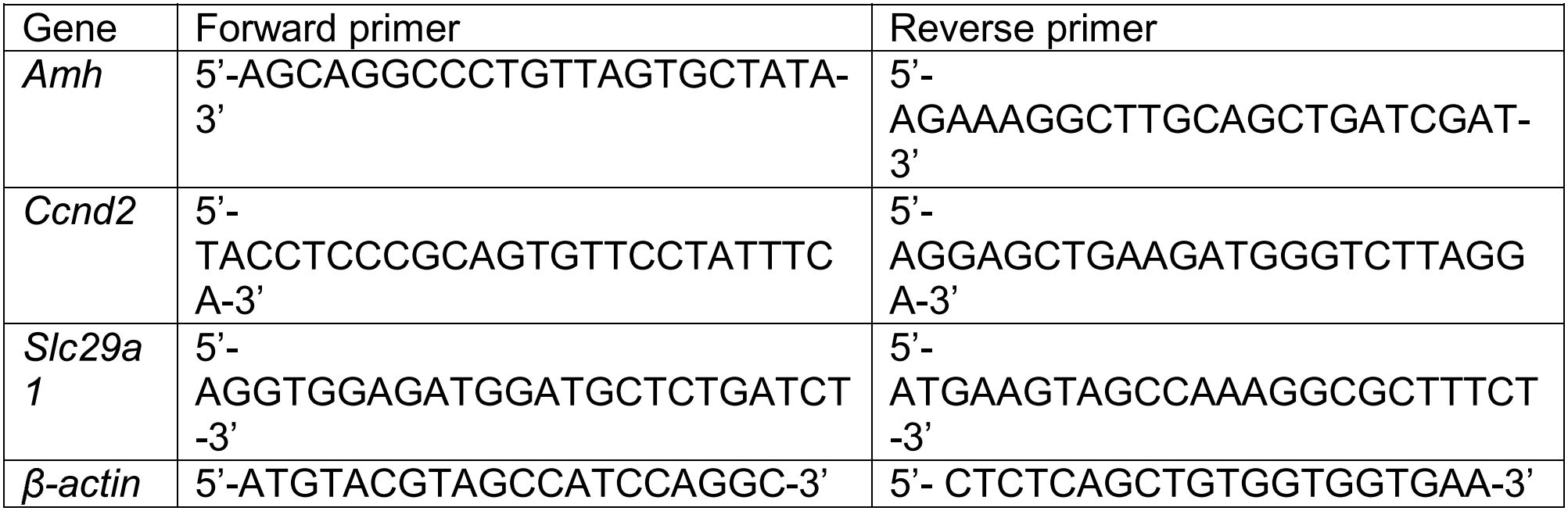

For western blot analysis of Amh and Ccnd2, one testis from animals was resuspended in 200µl of RIPA lysis buffer (Cat # 89900, Thermo Fisher Scientific) supplemented with 1X protease inhibitor cocktail (Cat # 87786, Thermo Fisher Scientific) and 1X Phosphatase inhibitor cocktail (Cat # 78420, Thermo Fisher Scientific). Testicular tissues were homogenized using plastic pestle in a microcentrifuge tube and incubated overnight at 4°C with constant rocking. The following day, lysates were centrifuged at 14000g for 30 min at 4°C. The supernatants were collected and protein concentrations were determined using a BCA protein assay kit (Cat # 23225, Thermo Fisher Scientific). A total of 25µg of protein per sample was separated by 10% SDS-PAGE and transferred ono a nitrocellulose membrane (Cat # 1620115, BioRad). The membranes were blocked with 5% blocking reagent (Cat #1706404XTU, BioRad) prepared in 1X Tris-Buffered saline (TBS) for 1 hour at room temperature with constant rocking. The blocked membranes were incubated overnight at 4°C with primary antibodies against AMH (14461-1-AP), CCND2 (10934-1-AP), Alph-tubulin (sc-5286), and β-actin (sc-47778) each at 1:1000 dilution. The following day, membranes were washed three times with 1X TBS containing 0.5% Tween20 (TBST) and subsequently incubated with HRP conjugated secondary antibodies (sc-2357; sc-516102) at 1:2500 dilution for 2 hours at room temperature. Following additional washes with TBST, membranes were incubated with SuperSignal West Pico Plus chemiluminescent substrate (Cat # 34577, Thermo Fisher Scientific) for 3 min. Chemiluminescent signals were detected and imaged using Chemidoc imaging system (BioRad).

For immunofluorescence, testicular tissues fixed in 4% PFA and embedded in parafilm were sectioned, deparaffinized, and rehydrated, followed by heat antigen retrieval using citrate-based antigen retrieval solution (Cat # H-3300, Vector laboratories). The tissue sections were subsequently washed in phosphate buffer saline (PBS), permeabilized with 0.25% Triton X-100 in PBS and blocked with 5% goat serum (G9023, Sigma Aldrich). The sections were incubated overnight at 4°C with Rabbit polyclonal anti-Rlim antibody ^15^ and with Alexa Fluor® 568 Goat Anti-Rabbit IgG (Invitrogen, A11036) the following day. Immuno stained sections were imaged using a Nikon Confocal microscope (Nikon, ECLIPSE Ti2).

#### Analysis of cytosine methylation via MethylSeq

Whole-genome DNA methylation libraries were prepared using the NEBNext® Enzymatic Methyl-seq Kit (NEB, E7120S). A total of 100 ng of sperm DNA, sheared to an average fragment length of 300 bp by sonication, served as the starting material. The fragmented DNA underwent end repair and A-tailing using the NEBNext Ultra II End Prep Kit (NEB, E7103) following the manufacturer’s instructions. The reaction mixture was incubated in a thermal cycler at 20°C for 30 minutes, followed by 30 minutes at 65°C, with the heated lid set to ≥ 75°C, and subsequently held at 4°C. Following end preparation, EM-seq adaptors were ligated using the NEBNext Ultra II Ligation Master Mix and Ligation Enhancer. The ligation reaction was incubated at 20°C for 15 minutes in a thermal cycler with the heated lid turned off. The adaptor-ligated DNA was then purified using NEB beads according to the manufacturer’s protocol. For the oxidation of 5-methylcytosines and 5-hydroxymethylcytosines, the TET2 Reaction Buffer was prepared by combining 100 μL of TET2 Reaction Buffer with the TET2 Reaction Buffer Supplement and mixing thoroughly. The reconstituted buffer was stored at −20°C and used within four months. A 500 mM Fe(II) solution was freshly diluted by adding 1 μL of the Fe(II) solution to 1,249 μL of nuclease-free water and used immediately. Oxidation reactions were carried out by combining 45 μL of adaptor-ligated DNA with 5 μL of the diluted Fe(II) solution and oxidation enzymes. The reaction mixture was incubated at 37°C for 1 hour in a thermal cycler with the heated lid set to ≥ 45°C, followed by an additional 30-minute incubation at 37°C and cooling to 4°C. The oxidized DNA was purified using NEB beads. For DNA denaturation, 4 μL of pre-chilled formamide (Sigma-Aldrich) was added to 16 μL of oxidized DNA. The mixture was incubated at 85°C for 10 minutes in a pre-heated thermal cycler with the heated lid on and then immediately placed on ice. Deamination of cytosines was performed by adding the APOBEC enzyme and reaction buffer components to the denatured DNA, resulting in a final reaction volume of 100 µL. The reaction was incubated at 37°C for 3 hours in a thermal cycler with the heated lid set to ≥ 45°C, followed by overnight storage at 4°C. The deaminated DNA was purified using NEB beads. Final library amplification was conducted using NEBNext Q5U Master Mix with the following thermal cycling conditions: an initial denaturation at 98°C for 30 seconds; six cycles of 98°C for 15 seconds, 62°C for 30 seconds, and 65°C for 60 seconds; followed by a final extension at 65°C for 5 minutes, and the reaction was held at 4°C.

#### DNA methylation data analysis

Whole-genome DNA methylation data were analyzed using methylCtools (https://github.com/hovestadt/methylCtools/tree/master). The analysis began by converting the reference genome (mm10) into a bisulfite-converted reference file (mm10.conv.fa) using the methylCtools faconv command. The converted reference genome was then indexed with the bwa index command to generate the mm10.conv.bwt file required for subsequent alignments. Additionally, genomic position information was extracted from the reference genome using the methylCtools fapos command, resulting in the mm10.pos file. Paired-end sequencing reads (reads1.fq and reads2.fq) underwent C-to-T conversion using the methylCtools fqconv command, generating reads1.conv.fq and reads2.conv.fq. These converted reads were aligned separately to the bisulfite-converted reference genome using the bwa aln command, producing reads1.conv.sai and reads2.conv.sai files. Paired-end alignments were then combined and converted into BAM format using the bwa sampe and samtools view commands, resulting in reads.conv.bam. The aligned reads were further processed using the methylCtools bconv command and sorted with samtools sort, yielding reads.bam. Duplicate reads were identified and marked using the Picard MarkDuplicates tool, resulting in the final aligned file (sample.bam). Methylation calling was performed using the methylCtools bcall command to generate the final methylation call file (sample.call). Differentially methylated regions (DMRs) were identified using DSS (https://bioconductor.org/packages/devel/bioc/vignettes/DSS/inst/doc/DSS.html).

#### ATAC-seq

Cauda epididymal sperm were resuspended in RDD buffer and treated with (∼0.1 unit per µL) DNase I (Qiagen 79254) at room temperature for 10 min. After washing with PBS, sperm were washed and treated with 50 mM DTT in PBS and quenched by 100 mM NEM (N-Ethylmaleimide), then pelleted and washed with PBS. For ATAC-seq, ∼1000-2,000 testicular germ cells (spermatocytes or round spermatids), or ∼100,000 DTT-treated sperm, were on-ice lysed with hypotonic lysis buffer (10 mM Tris-HCl pH 7.4, 10 mM NaCl, 3 mM MgCl2, 0.1% NP-40, 0.1% Tween-20, and 0.01% digitonin) for 10 min. Sperm were then resuspended in Tagmentation buffer (10 mM TAPS-NaOH pH 8.5, 5 mM MgCl2, 10% DMF, 0.05% Digitonin) and tagmentation was conducted by adding Tn5 transposase (Diagenode, C01070012) at 1:20 and incubated at 37C for 30min. Reaction was stopped by SDS and Proteinase K and incubated at 55°C overnight. SDS was quenched by tween-20 and library amplification was done with 1× NEBNext High-Fidelity PCR Master Mix containing 0.5 µM indexed primers using the following PCR conditions: 72°C for 5 min; 98°C for 3 min; and 14 cycles at 98°C for 15 s, 63°C for 30 s, and 72°C for 1 min. Libraries were paired-end sequenced on an Illumina NextSeq 500 platform.

#### ATAC-seq data analysis

Paired-end ATAC-seq reads were adapter-trimmed and aligned to the mm10 genome using Bowtie 2 (Version 2.3.2) with the parameters: -t -q -N 1 -L 25 -X 2000 no-mixed no-discordant. All unmapped reads, non-uniquely mapped reads and PCR duplicates were removed. MACS2 was used for peak calling with parameters: --no-lambda --no-model. Reads with insert size larger than 150 bp were separated and used for nucleosome positioning analysis. TSS enrichment analysis was done using HOMER.

#### sncRNA-seq

Cauda sperm purification and total RNA extraction were performed as described in ^9^. The construction of sncRNA sequencing library was a scaled up version of the ultra-low input protocol in ^59^, with some modifications. In brief, 5 μl total RNA containing 30 to 50 ng RNA was used for sncRNA library preparation. For 3’-ligation, 6.6 µl of 3′ ligation mix containing 1× T4 RNA Ligase Buffer (New England Biolabs), 1 μM pre-adenylated 3′ adapter (/5rApp/TGGAATTCTCGGGTGCCAAGG/3ddC/; Integrated DNA Technologies), 35.5% PEG-8000 (New England Biolabs), 0.1% Tween-20 (Sigma-Aldrich), 1 U/μl RNaseIN Plus, and 21.3 U/μl T4 RNA Ligase 2 Truncated KQ (New England Biolabs), was added to each tube and the tubes were incubated at 4 °C for 18 h. The cDNA synthesis primer was then pre-annealed to the 3′-ligation products by adding 1.25 μl of the reverse transcription primer mix containing 5.2 μM reverse transcription primer (GCCTTGGCACCCGAGAATTCCA; Integrated DNA Technologies), 13.5 μM adenosine triphosphate (ATP, New England Biolabs), and 1% Tween-20) to each tube, heating at 65 °C for 1 min, 37 °C for 2 min, 25 °C for 2 min, and holding at 4 °C. 5’ adapters were then ligated by adding 3.9 μl per tube of 5′ ligation mix containing 1× T4 RNA Ligase Buffer, 30.75% PEG-8000, 0.1% Tween-20, 0.5 μM 5′ adapter (rCrUrArCrArCrGrArCrGrCrUrCrUrUrCrCrGrArUrCrUr(N1:25252525)r(N1)r(N1)r(N1)r(N1)r(N1)r(N1)r(N1)r(N1)r(N1); Integrated DNA Technologies), 1.25 U/μl T4 RNA Ligase 1 (Ambion) and incubated at 37 °C for 2 h, and held at 4 °C. cDNA synthesis was then carried out by adding 19.25 μl of reverse transcription mix containing1.88x 5× RT Buffer (Thermo Fisher Scientific), 1.25 mM dNTPs (Promega), 0.1875% Tween-20, 1.875 U/μl RNaseIN Plus, and 9.375 U/μl Maxima H Minus Reverse Transcriptase (ThermoFisher Scientific) to each tube, and heating at 50 °C for 1 h, then 85 °C for 5 min, and holding at 4 °C. Finally, the sncRNA libraries were indexed via PCR by combining 0.75 μl of 20 μM forward primer (AATGATACGGCGACCACCGAGATCTACACATGGCTTCTAACACTCTTTCCCTACACGACGCTCTTCCG; Integrated DNA Technologies) and 3.2 μl of PCR mix containing 1.5× Q5 Hot Start High-Fidelity 2× Master Mix (New England Biolabs), 0.15% Tween-20, and 0.94 μM reverse index primer (Illumina TruSeq small RNA index primers) to each tube. Tubes were then incubated at 98 °C for 30 s followed by 10-12 cycles of 98 °C for 15 s, 65 °C for 30 s, 72 °C for 30 s, and then a final incubation at 72 °C for 5 min, and holding at 4 °C. 8%TBE gel was used to purify the libraries. The bands at 160 to 190 bp were cut and precipitated for QC by means of fragment analysis. The libraries were sequenced using Illumina NextSeq 500/550.

Some sperm sncRNA samples were also sequenced with Illumina small RNA TruSeq kit. The library preparation was carried out as in (Gu et al. 2013). In brief, small RNAs at length of 18 -40nt were selected with a 15% Polyacrylamide with 7M Urea and 1X TBE gel. After purification of the selected small RNAs, the small RNAs were then subjected to ligation of a 3’ adaptor and then a barcoded 5’ adaptor as described in ^60^. The libraries were converted to DNA using Superscript III (Invitrogen) and amplified by PCR, to first add short primer tails and then longer primer tails, providing the products with the correct adaptor sequences for deep sequencing. Libraries were sequenced with Illumina NextSeq 500/550.

#### Small RNA-seq data analysis

Small RNA sequencing data were processed by first removing adapter sequences using cutadapt (version 2.9) and eliminating PCR duplicates with seqkit (version 0.14.0). The trimmed and deduplicated reads were subsequently analyzed using both DolphinNext (https://github.com/dolphinnext) and tRAX (version 1.0.0; http://trna.ucsc.edu/tRAX/). For the DolphinNext pipeline, reads were mapped using Bowtie (version 1.1.0) to annotated rRNA, snoRNA, snRNA, tRNA sequences, and then to microRNAs, to mitochondrial tRNAs, to other mitochondrial transcripts, to unique piRNAs, to repeatmasker, and ultimately to Refseq mRNAs in descending order of priority. The abundance of each small RNA category was normalized to the total sequencing depth. Additionally, tRAX was used to process the same set of trimmed and deduplicated reads with default parameters. The results obtained from tRAX were consistent with those generated by the DolphinNext pipeline.

#### Mitochondrial DNA content in sperm

Sperm DNA extraction followed published method ^61^ with minor modifications. Purified cauda sperm were lysed in buffer containing 10 mM Tris-HCl pH8.0, 25 mM EDTA, 1% SDS, 75 mM NaCl, 0.05% TritonX-100, 42 μM DTT, and 0.8 mg/ml proteinase K. The samples were incubated at 50°C overnight. DNA was separated by treating lysate with pheno/chloroform/isoamyl (24:24:1) twice followed by DNA precipitation with two volumes of 100% ethanol at - 80°C for 1 h. DNA was pelleted by centrifugation at 14000 rpm for 30 min followed by washing once with 70% ethanol. DNA was finally dissolved in water and stored in −80°C.

Mitochondrial DNA content was quantified by q-PCR ^62^. A pair of *B2m* primers specific to nuclear genome (forward: ATGGGAAGCCGAACATACTG, reverse: CAGTCTCAGTGGGGGTGAAT) and a pair of mitochondrial specific primers (forward: CTAGAAACCCCGAAACCAAA, reverse: CCAGCTATCACCAAGCTCGT) were used to determine the relative mitochondrial DNA content in knockout and control sperm.

#### Southern Blot analysis

Sperm DNA was prepared as described above. For liver DNA, it was extracted as above but no DTT was added in lysis buffer. The DNA was digested with EcoRI (NEB, Cat# R3101) following the manufacturer’s protocol. Southern blot analysis was performed as described in Wheeler et al. (2019) with modifications. Briefly, following digestion, 0.5 μg of liver DNA and 2 μg of sperm DNA per lane were loaded onto a 1% agarose gel and electrophoresed at a constant 35 V overnight. The gel was then treated with 0.1 N HCl to partially depurinate the DNA to facilitate transfer, followed by incubation in denaturing solution (0.5 N NaOH, 1.5 M NaCl) to convert double-stranded DNA to single-stranded molecules. DNA was transferred onto an Amersham Hybond-N+ positively charged nylon membrane (Cytiva, Cat# RPN303B) by upward capillary transfer in 20 × SSC overnight. The membrane was baked at 80 °C for 2 h to fix the DNA onto the membrane, then prehybridized in 6 ml DIG Easy Hyb buffer (Roche, Cat# 11603558001) at 42 °C for 3 h. Hybridization was performed by adding 6 ml of prewarmed hybridization buffer containing a DIG-labeled mitochondrial probe and incubating at 42 °C overnight.

The membrane was washed twice with 2× SSC containing 0.1% SDS for 5 min each at 32 °C, followed by two additional washes with 0.5× SSC containing 0.1% SDS for 15 min each at 50 °C. The membrane was then equilibrated in maleic acid buffer (0.1 M maleic acid, 0.15 M NaCl, pH 7.5) for 5 min on an orbital shaker and blocked in blocking buffer (1% blocking reagent (Roche, Cat# 11096176001), 1× maleic acid buffer, 0.015% SDS) for 30 min at room temperature. Anti-DIG-AP antibody (1 μl; Roche, Cat# 11093274910) was added to the blocking buffer, and the membrane was incubated for an additional 1 h at room temperature. The membrane was then washed three times with sterile water, followed by two washes with maleic acid buffer containing 0.3% Tween-20 and 0.015% SDS for 15 min each with shaking, and equilibrated in detection buffer (0.1 M Tris-HCl, 0.1 M NaCl, pH 9.5) for 2 min. Detection was performed by applying CDP-Star (Roche, Cat# 116856270001) diluted at 1:100 in detection buffer to the membrane. The membrane was wrapped in plastic wrap, incubated at 37 °C for 5 min, and imaged using an Amersham™ ImageQuant™ 800 system (Cytiva, Cat# 29399481).

### Synthesis of digoxigenin(DIG)-labeled mtDNA probes

Four probes were designed along the circular mitochondrial genome using the following primers: probe 1 (forward: 5’-CTAGAAACCCCGAAACCAAA-3’, reverse: 5’-CCAGCTATCACCAAGCTCGT-3’); probe 3 (forward: 5’-CGCCCCATTCCACTTCTGATTA-3’, reverse: 5’-AGAAGTGAGATTGAGTTGATGGTT-3’); probe 4 (forward: 5’-ACATGGCCTCACATCATCACTC-3’, reverse: 5’-GTTGGTTAGTTTGCCGCGTTG-3’); probe 6 (forward: 5’-GGCCCATTAAACTTGGGGGT-3’, reverse: 5’-AGTTTTGGTTCACGGAACATGA-3’). The Basic Local Alignment Search Tool (BLAST) was used to confirm that each probe had minimal homology to the nuclear genome. DIG-labeled probes were synthesized using the PCR DIG Probe Synthesis Kit (Roche, Cat# 11636090910).

#### Western blot analysis for mitochondrial proteins

Control and cKO sperm were collected from cauda epididymis in PBS. Sperm pellets were suspended in reducing SDS buffer (0.2 M Tris-HCl, pH 6.8, 0.4 M DTT, 8%(w/v) SDS, 4.3 M Glycerol, and 6 mM Bromophenol) and boiled for 10 min. Samples were then centrifuged at 20,000 g for 10 min at 4°C. Supernatants were separated in 10% SDS-PAGE and proteins were transferred to PVDF membranes (Thermoscientific, Cat# 88518). Subsequently, membranes were blocked with 3% dried milk in Tris-buffered saline with 0.1% Tween-20 for 1 h at room temperature and then probed with Total OXPHOS Rodent WB Antibody Cocktail (Abcam, AB110413) at the dilution of 1: 1000 in blocking buffer at 4 °C overnight. ACTB (Invitrogen, Cat# PA1-183) was used as internal control at the dilation of 1: 5000 in blocking buffer. Membranes were washed on the following day three times for 10 min with TBST, incubated with corresponding peroxidase-conjugated secondary antibody and washed three times for 10 min with TBST prior to visualization by chemiluminescence (SuperSignalTM West Atto Ultimate, ThermoScientific, Cat# A38555). Imaging was acquired by using an Amersham™ ImageQuant™ 800 system (Cytiva, Cat# 29399481).

Key resources Table:

| Material | Description | Source/reference | Additional information |
|---|---|---|---|
| Antibody |  | <sup>15</sup> | IF: 1:1000 |
|  | Rabbit anti-RLIM (rabbit polyclonal) |  |  |
| Antibody | Rabbit anti-AMH (rabbit polyclonal) | 14461-1-AP, Protein tech | 1:1000 |
| Antibody | Rabbit anti-CyclinD2 | 10934-1-AP, Protein tech | 1:1000 |
| Antibody | Mouse alpha-tubulin (mouse monoclonal) | sc-5286, Santa Cruz | 1:1000 |
| Antibody | Mouse Beta-actin (mouse monoclonal) | sc-47778, Santa Cruz | 1:1000 |
| Antibody | Mouse anti-rabbit IgG-HRP | sc-2357, Santa Cruz | 1:2500 |
| Antibody | Mouse IgG HRP | sc-516102, Santa Cruz | 1:2500 |
| Antibody | Alexa Fluor® 568 Goat Anti-Rabbit IgG | A11036, Invitrogen | 1:500 |

### Data availability statement

All deep sequencing data are accessible at GEO, Accession # GSE357813.

## SUPPLEMENTARY MATERIALS

Supplementary Tables S1-10 Supplementary Figures S1-7

## SUPPLEMENTARY TABLES

**Table S1. RNA-seq data for F1 tissues of *rlim* cKO males**. RNA-seq data, normalized to tpm, are shown for the indicated tissues for F1 offspring of wild-type (*Rlim fly*/Y, no *Cre* driver) or *rlim^Amh^* cKO (*Rlim fly*/Y; *Amh*:*Cre*). Offspring were either maintained on control chow, or subject to high fat challenge for 4 weeks, as indicated (Ctrl vs HFD).

**Table S2. RNA-seq data for Sertoli cells isolated from *rlim* cKO males**. RNA-seq data are shown for Sertoli cells isolated from adult WT or *rlim* cKO animals at ∼10-12 weeks of age, for the *rlim^Amh^* or *rlim^Sf^*^1^ systems, as indicated.

**Table S3. Proteomics data for Sertoli cells, spermatocytes, and round spermatids**. Sheets show protein abundance, and phosphopeptide abundance, for round spermatids, spermatocytes, and Sertoli cells isolated from WT and *rlim* cKO males (n=3 each). “Scaled_combined_forcluster” sheet contains normalized data both for overall protein abundance as well as specific phosphopeptides (highlighted in bold).

**Table S4. Polar metabolite levels for Sertoli cells isolated from *rlim* cKO males**. Mass spectrometry data for 5 wild-type and 5 *rlim* cKO Sertoli cell samples, as indicated.

**Table S5. RNA-seq for WT and cKO Sertoli cells across puberty.** Normalized RNA-seq data for Sertoli cells isolated from WT and *rlim* cKO animals at PND12, 21, 28, or 35 (n=3 replicates each), as indicated.

**Table S6. RNA-seq for isolated WT and cKO Sertoli cells in response to androgen stimulation**. Data for isolated Sertoli cells treated with R1881. Sheets represent two independent replicate experiments.

**Table S7. Cis-acting epigenetic changes in *rlim^Amh^* cKO sperm**. Significant changes in cytosine methylation (Methyl-seq), or chromatin accessibility (ATAC-seq) in rlim cKO vs WT sperm are listed in the indicated sheets. For cytosine methylation, note that the two highlighted intervals are artifacts of the multicopy transgene used in construction of the *Amh*:Cre driver.

**Table S8. sncRNA-seq data for *rlim* cKO, *Amh* OE, and Amh-injected WT males**. Small RNA sequencing data, mapped to the indicated RNA categories (rRNA fragments, tRNA fragments, microRNAs, etc.), are shown for five experimental batches: two replicates of *rlim^Amh^* cKO, one replicate of *rlim^Sf^*^1^ cKO, and two replicates of wild-type animals injected with recombinant Amh protein. *Amh* OE transgenic animals were matched with replicate 1 wild-type animals from the injection experiments.

**Table S9. Mass spectrometry data for *rlim* cKO, *sf1* cKO, and matched WT cauda sperm samples**. Protein abundance measurements for cauda sperm samples isolated from the indicated genotypes.

**Table S10. RNA-seq data across spermatogenesis for *rlim^Amh^* cKO males, and for *Amh* OE males**. RNA-seq data, normalized to tpm, are shown for primary spermatocytes, early round spermatids, and late round spermatids (isolated by elutriation – **Methods**) for the indicated paternal genotypes.

## SUPPLEMENTARY FIGURES

**Supplementary Figure S1.**
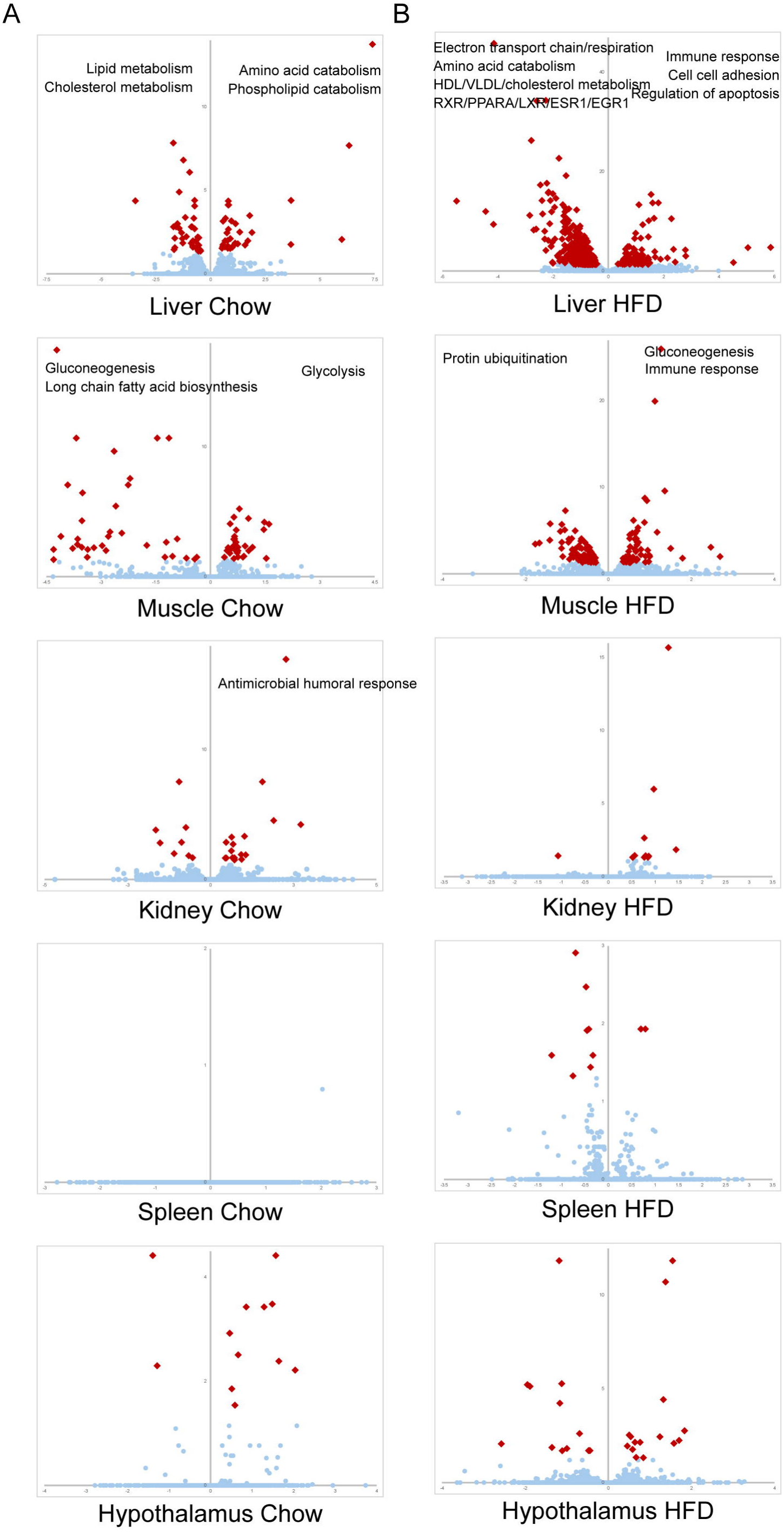
Metabolic characterization of *rlim* KO animals and their WT offspring. RNA-seq analysis in F1 tissues collected from offspring of WT vs *rlim* cKO fathers. For each tissue, (A) shows volcano plot for tissues collected from animals consuming chow diet, along with a handful of enriched GO annotations, as in **Figs. 1I-J**. (B) shows the same analyses, but for tissues collected from animals after 4 weeks of HFD consumption. As gene expression effects following HFD largely, if not entirely, reflect the altered physiological state of the leaner *rlim* cKO F1 offspring (Fig. 1), we focused analysis on gene expression changes observed under control conditions, which have the potential to identify direct epigenetically-regulated target genes whose misregulation could contribute to the altered physiological response to HFD challenge. Overall, metabolism-related GO terms were enriched among significantly misregulated genes in offspring tissues: amino acid catabolism and related terms were enriched among downregulated genes in WAT (Fig. 1I) but were upregulated in liver, fat storage genes were downregulated in liver, and glycolysis genes were upregulated and gluconeogenesis genes were downregulated in muscle. *rlim* cKO offspring thus exhibit subtle metabolic regulatory changes prior to HFD challenge, potentially contributing to the gross differences in physiological response to HFD. That said, close examination of potential causal drivers of the resistance to weight gain revealed a handful of weak candidates for a direct epigenetic response in the F1 generation. *Lbp*, *Mogat2*, and *Elovl3* are all downregulated in WAT in both diets, *Ucp3* is upregulated in muscle in both diets, *G0s2* is downregulated in liver in both diets, and *Angptl8* is downregulated in liver under chow conditions. While perturbations of all these genes have been associated with altered weight trajectories in various contexts, none of these genes represents a particularly strong candidate for the reprogrammed state here; for instance, although *lbp* (downregulated in our WAT data) knockout animals resist weight gain on HFD, this results from browning of WAT ^63^, yet we do not find any evidence for WAT browning in our RNA-seq data. Taken together, we consider these misregulated genes to be plausible but unlikely candidates to be direct epigenetic targets of paternal *rlim* function. Alternative explanations include 1) epigenetic changes in tissues not surveyed here (intestine and more defined brain regions could explain the altered feeding behavior, while brown adipose tissue could affect energy expenditure), or 2) “silent” epigenetic changes, in which a cytosine methylation change (for example) at a HFD-regulated promoter does not affect mRNA abundance under chow conditions, but specifically impacts gene regulation and weight control in response to HFD. Further attempts to define the causal epigenetic changes underlying physiological changes in F1 offspring will be reserved for future studies, as our focus here is on signaling in the paternal generation.

**Supplementary Figure S2.**
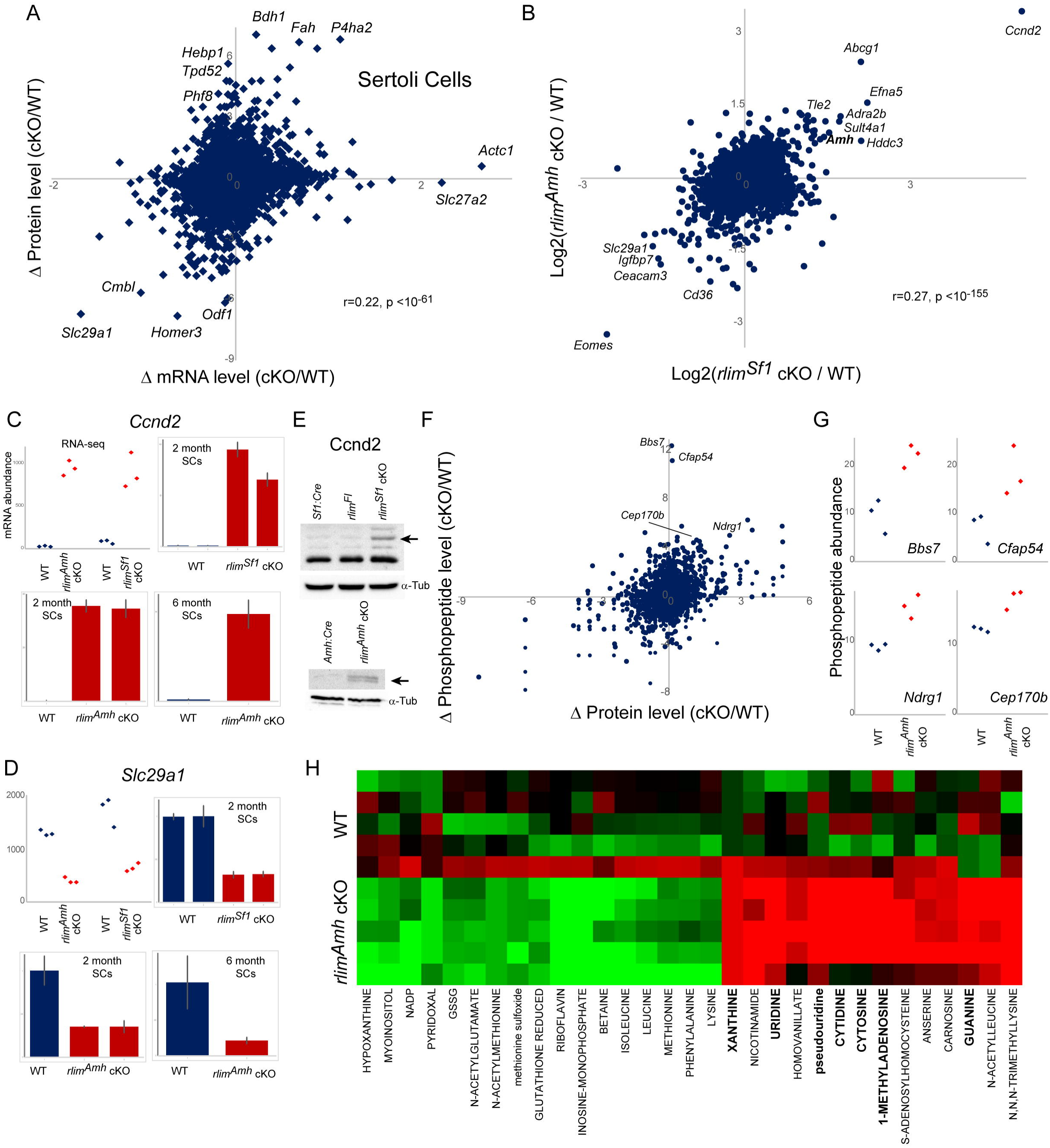
**Rlim effects on Sertoli cells.**A) RNA changes in *rlim* cKO Sertoli cells are reflected in changes to protein abundance. Scatterplot compares effects of *rlim^Amh^* cKO on mRNA abundance (x axis) to effects on protein abundance (y axis), confirming the expected significant correlation. Notably, a handful of proteins (Hebp1, Tpd52, Phf8, etc.) exhibit Rlim-dependent changes in abundance in the absence of changes to their mRNA abundance, representing potential candidates for direct degradation targets of the Rlim E3 ubiquitin ligase. That said, only one of these proteins – Phf8 – has a clear connection to the broad transcriptional effects observed in *rlim* cKO Sertoli cells, but Phf8 acts as a co*activator* for androgen receptor (AR) in prostate cancer cells ^64^; its overexpression would therefore be expected to enhance AR-driven gene regulation, rather than dampening it as observed in *rlim* cKO Sertoli cells (see Fig. 4). Otherwise, none of the potentially direct degradation targets of Rlim identified here appears likely to play a causal role in driving the transcriptional changes seen in *rlim* cKO Sertoli cells, suggesting that Rlim supports AR-mediated gene regulation by some alternative mechanism (see **Discussion**). B) Significant correlation between two different *rlim* Sertoli cell cKO models. Scatterplot compares effects of *rlim^Amh^* cKO (x axis) and *rlim^Sf1^* cKO (y axis) on Sertoli cell mRNA abundance (see also Fig. 3C). C) *Ccnd2* is repressed by Rlim. mRNA levels for *Ccnd2* are shown for our RNA-seq data (upper left panel, with replicates shown as individual dots), and validated by q-RT-PCR (remaining three panels, mean plus/minus standard deviation) for Sertoli cells (SCs) isolated from the indicated genetic backgrounds. D) mRNA abundance for *Slc29a1* (encoding the equilibrative nucleotide transporter Ent1) in the indicated Sertoli cell populations, shown as in panel (C). E) Rlim effects on Ccnd2 protein levels. Top panels show Western blots for Ccnd2 (and α-tubulin loading control) for Sertoli cells enriched by plating, bottom panel shows equivalent data for FACS-enriched Sertoli cells. In both cases, arrow indicates full-length Ccnd2 protein. F) Altered protein phosphorylation in *rlim* cKO Sertoli cells. Scatterplot shows changes in overall protein abundance in *rlim^Amh^* cKO Sertoli cells on the x axis, with corresponding changes to the same protein’s phosphopeptide(s) on the y axis. Both axes are shown as log_2_ fold change *rlim* cKO/WT. Highlighted proteins are cilia-enriched and are hyperphosphorylated in *rlim^Amh^* Sertoli cells, consistent with the overexpression of cyclins D1 and D2 in these cells. G) Plots show phosphopeptide abundance (log2 scale) for peptides from four cilia-enriched proteins in WT and *rlim^Amh^* Sertoli cells. H) Levels of significantly-altered (t test p<0.05) polar metabolites from WT vs *rlim* cKO Sertoli cells. Heatmap colors show z score distance from each column’s median.

**Supplementary Figure S3.**
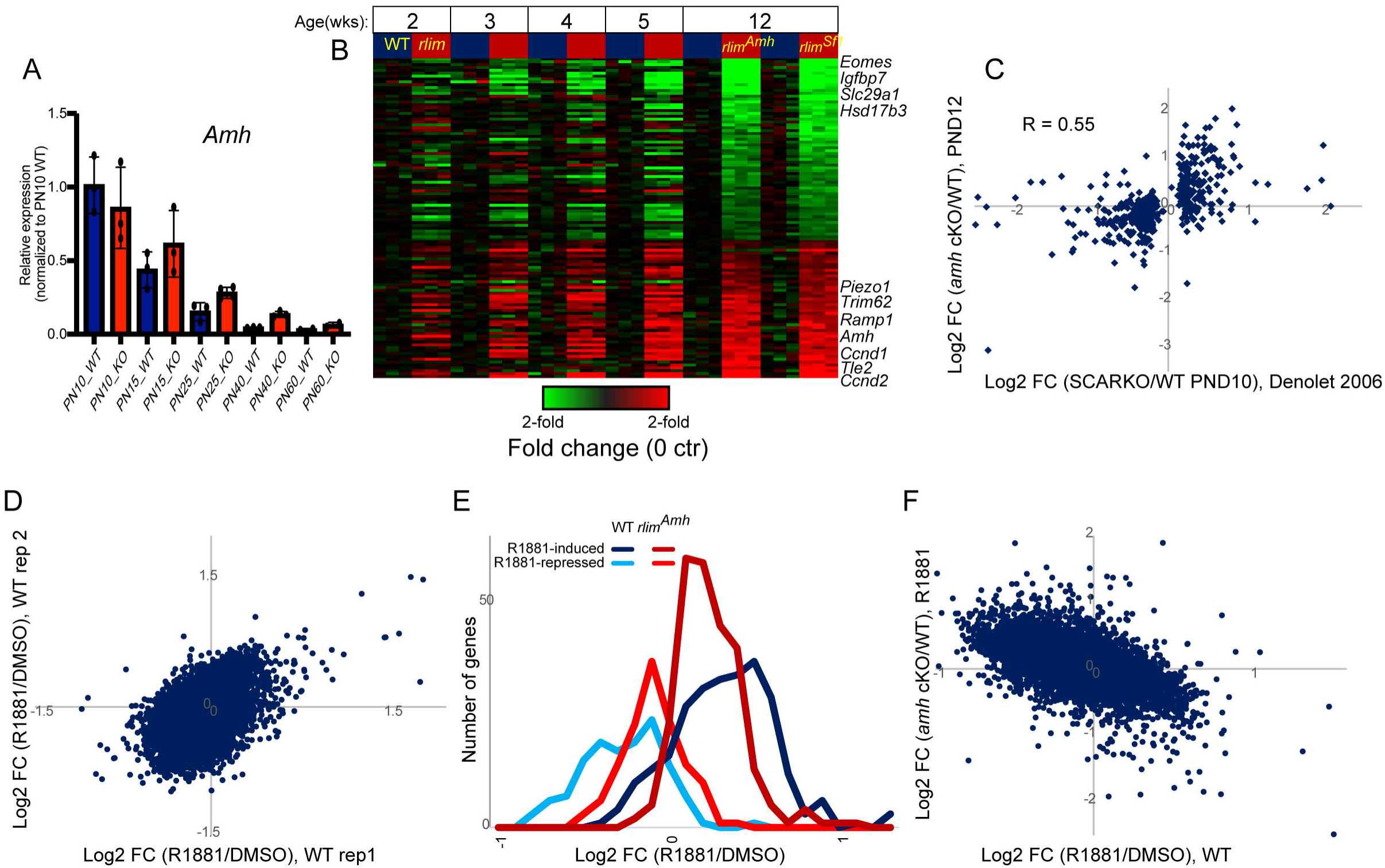
*rlim* cKO Sertoli cells are androgen-resistant. A) q-RT-PCR for *Amh* for testes isolated from WT or *rlim^Amh^* cKO testes at the indicated ages, confirming that puberty-associated *Amh* downregulation is blunted in the *rlim* cKO and validating RNA-seq data from Fig. 4A. B) Rlim effects on Sertoli cell gene regulation become more dramatic after puberty. Heatmaps show significant *rlim*-regulated genes in Sertoli cells (Fig. 3C) for Sertoli cells isolated at varying ages after birth. Each set of six samples (3 WT and 3 cKO) is normalized to the WT average for that same age. Rlim-regulated genes are moderately affected in the KO at PND12 (week 2), and become increasingly misregulated over the course of puberty. C) *rlim* cKO effects on prepubertal Sertoli cell gene regulation are strongly correlated with documented effects ^37^ of Androgen Receptor knockout in the SCARKO (Sertoli Cell-specific Androgen Receptor KnockOut) mouse. X axis shows Log_2_ fold change comparing SCARKO and WT Sertoli cells at PND10, y axis shows Log_2_ fold change *rlim* cKO/WT in PND12 Sertoli cells. D) Robust effects of androgen stimulation on Sertoli cell gene regulation. Scatterplot shows strong correlation between R1881 effects on Sertoli cells in replicate 1 (Fig. 4C) and a second independent replicate. E-F) R1881 effects on gene regulation are blunted in *rlim* cKO Sertoli cells. Plots mirror those in **Figs. 4E-F**, for the second replicate dataset.

**Supplementary Figure S4.**
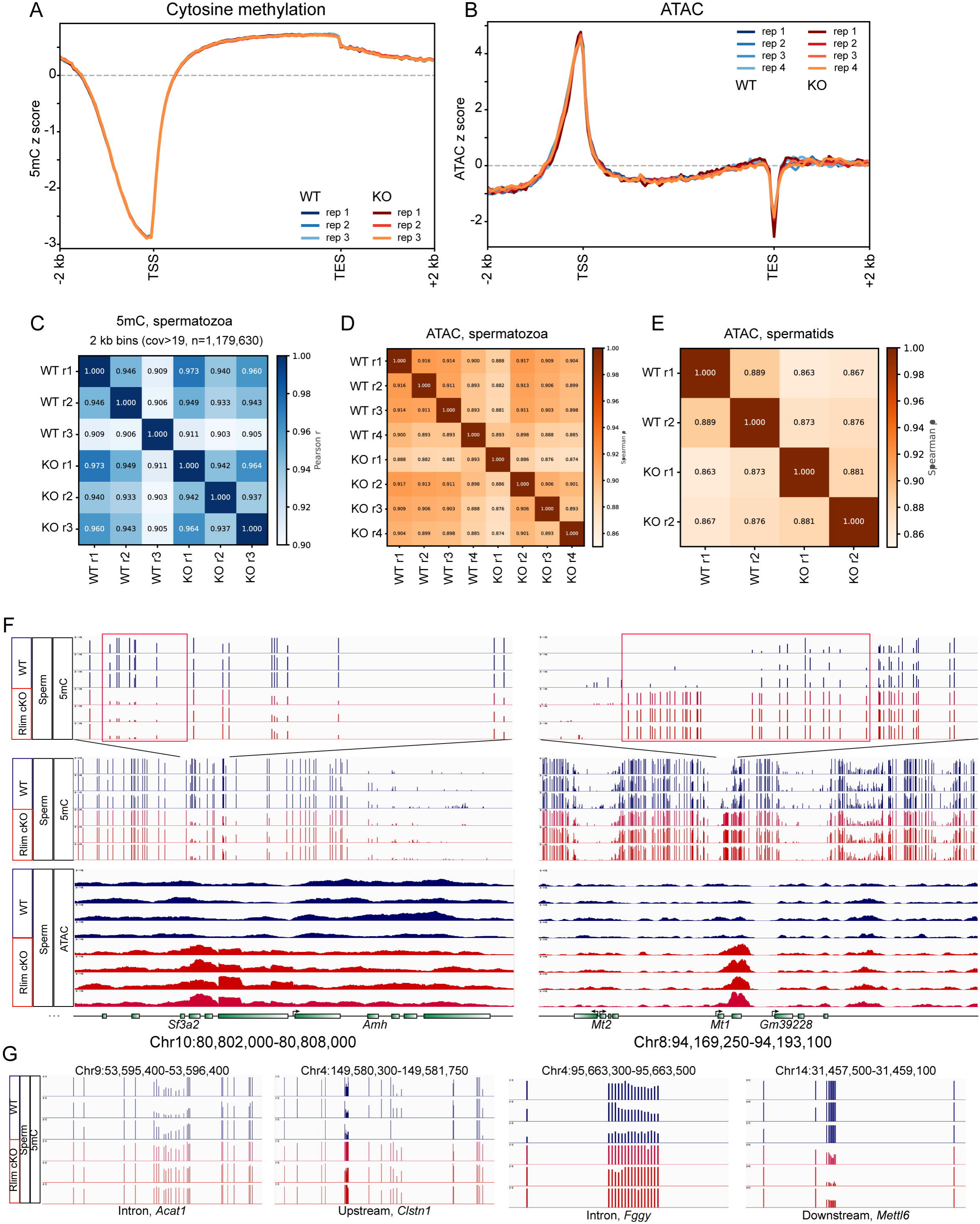
Cytosine methylation and ATAC changes in *rlim* cKO sperm. A-B) Metagenes show average 5mC levels (A) and ATAC-seq enrichment (B) in mature sperm. C-E) Correlation matrices for individual replicates for 5mC in spermatozoa (C), ATAC-seq in spermatozoa (D), and ATAC-seq in round spermatids (E). Correlations between individual WT replicates, or between individual mutant replicates, are indistinguishable from correlations between WT and mutant replicates. F) Genome browser tracks for 5mC and ATAC data across *Amh* (left) and *Mt1* (right). Top two panels show genome browser tracks for cytosine methylation data (MethylSeq), with top panel showing a zoom in on data from the middle panel. Bottom panel shows chromatin accessibility data (ATAC) for the same genomic loci. These loci represent the most significant differentially-methylated regions in *rlim^Amh^* cKO sperm (**Supplemental Table S7**). However, sequences from both *Mt1* and *Amh* genomic loci are present in the *Amh*:*Cre* driver in multi-copy arrays – reflected in very high read depth precisely across these loci (not shown) – driving the artifactual epigenomic changes observed at these two loci. G) 5mC data shown for four significant DMRs (**Supplemental Table S7**) between WT and *rlim* cKO sperm. Note that these modest (∼20% methylation changes across 3-6 CpGs) are typically distant from known regulatory elements, and are associated with genes unlikely to program metabolic effects in offspring.

**Supplementary Figure S5.**
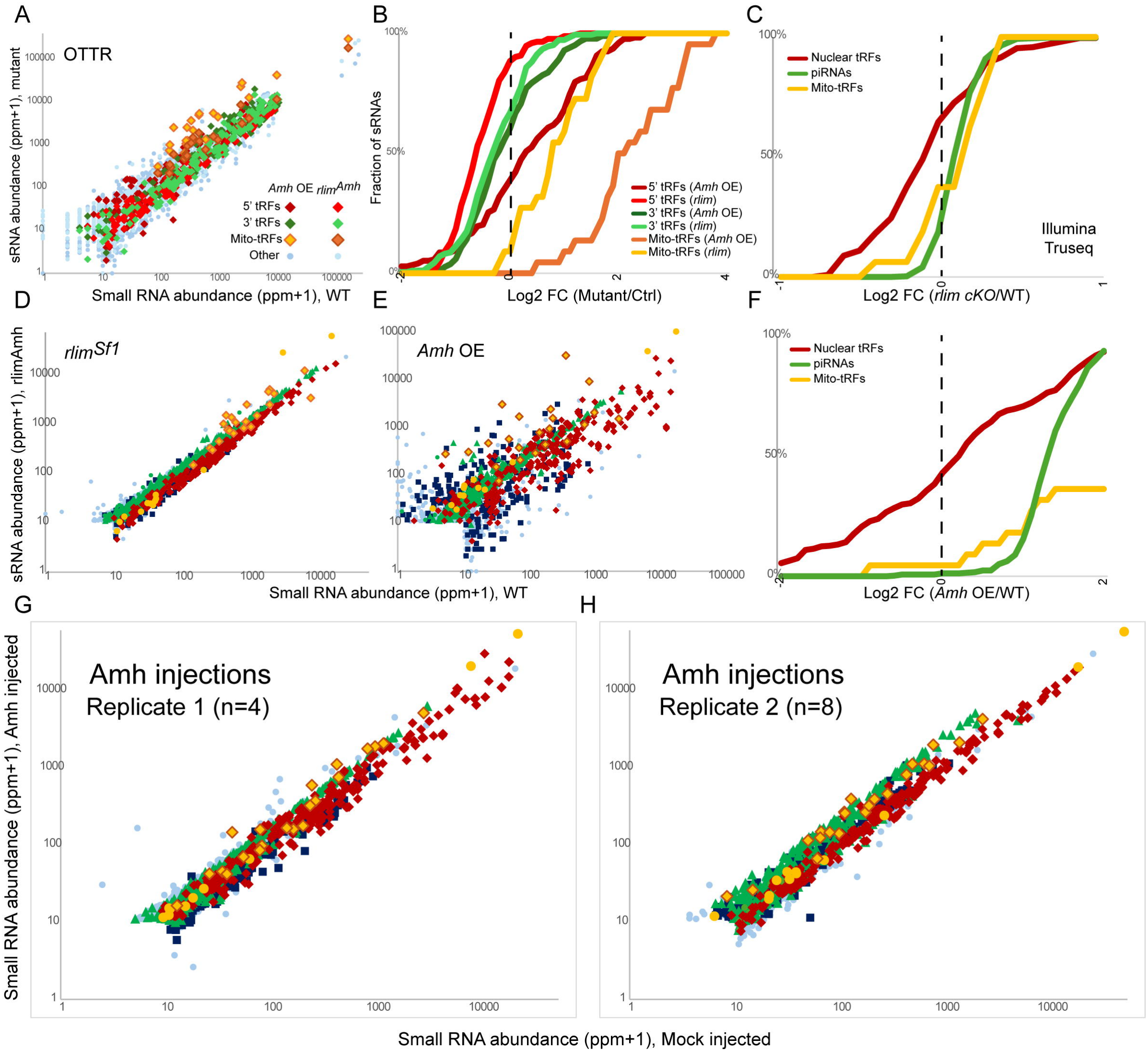
Amh overexpression controls sperm sncRNA levels. A) Scatterplot shows sncRNA levels measured by OTTR ^45^ in *rlim* cKO or *Amh* OE animals, plotted as in **Figs. 7B-C**. Note that here we analyze 5’ and 3’ tRNA halves separately, with both tRNA halves moderately downregulated in response to Amh overproduction. B) Cumulative distribution plots for the indicated RNA categories for the OTTR data, plotted as in **Figs. 7D-F**. C) Cumulative distribution plots for an additional set of replicate animals (n=6 each WT and cKO), run using the Illumina Truseq protocol. D) Scatterplot (as in panel A) for *rlim^Sf1^* sncRNAs. E) Scatterplot for *Amh* OE transgenic animals vs. matched controls. F) Cumulative distribution plots for the *Amh* OE system. G) Scatterplots for sncRNA (plotted as in **Figs. 7B-C**) for two independent replicate datasets for Amh-injected WT animals.

**Supplementary Figure S6.**
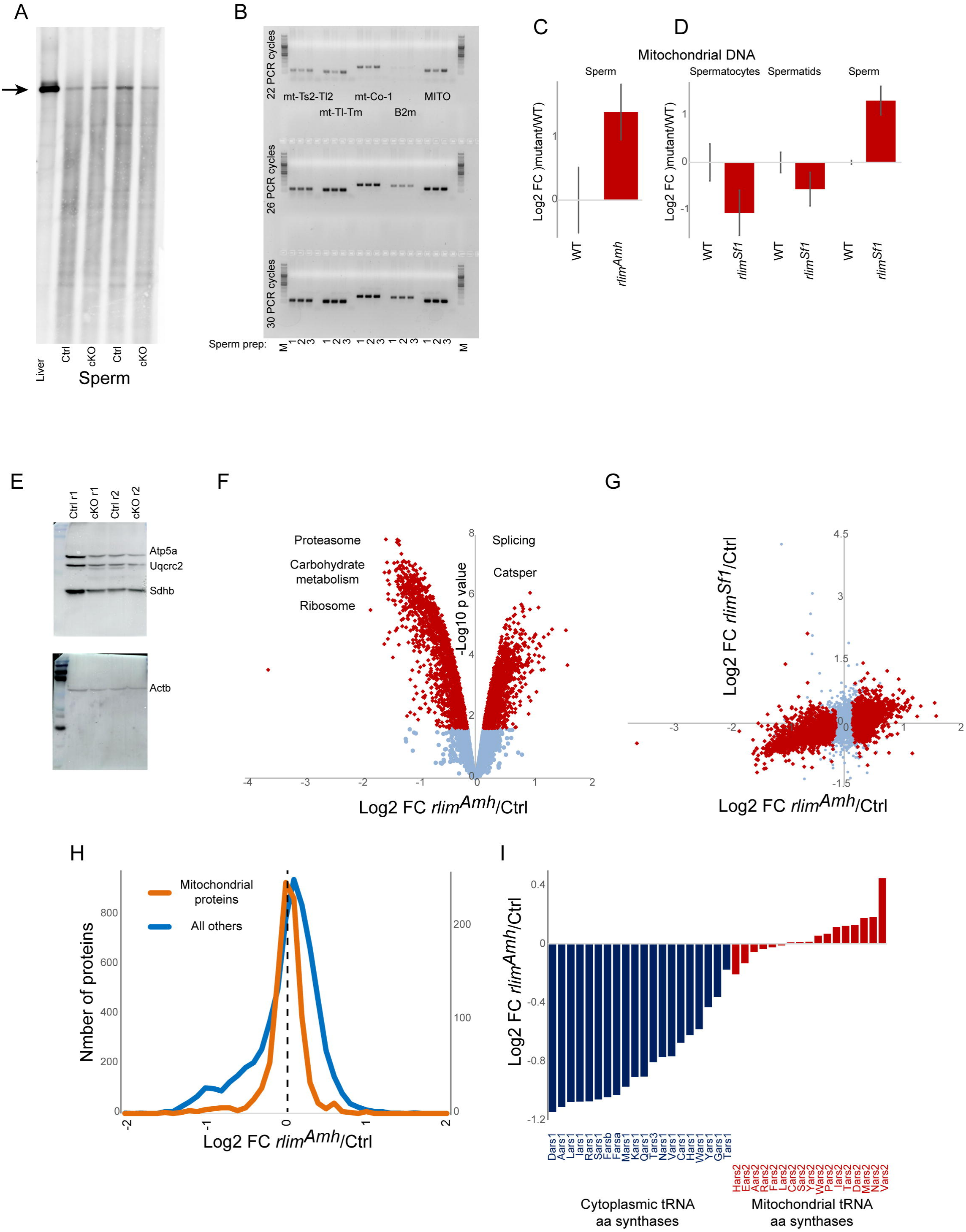
**Effects of *rlim* cKO on sperm mitochondria.** A) Southern blots for the mitochondrial genome confirm the expected degradation of the mitochondrial genome in cauda epididymal sperm. Arrow shows the expected size of the genomic band for intact mitochondrial DNA, as confirmed in the liver sample. Note that despite the extensive degradation in sperm, a subset of mitochondrial genomes remain intact. B) PCR for a variety of mitochondrial loci, or the nuclear *B2m* control, for three different cauda sperm preparations: (1) sperm following swim up but not treated with detergent; (2) swim up sperm treated with somatic cell lysis buffer; (3) sperm squeezed out of cauda, washed, and treated with somatic cell lysis buffer. Mitochondrial DNA remains detectable in mature cauda sperm, regardless of preparation method. C-D) Increased mitochondrial gDNA in *rlim* cKO sperm. q-PCR for the mitochondrial genome in matched WT and *rlim^Amh^* cKO (C) or *rlim^Sf1^* cKO (D) animals. E) Western blots for the indicated mitochondrial proteins, along with Actb loading control. F) Volcano plot shows changes in protein levels in cauda sperm in the *rlim^Amh^* mutant relative to control, as measured by mass spectrometry (**Supplemental Table S9**). Selected enriched GO terms are shown for up- and down-regulated proteins. G) Proteomic changes in *rlim* cKO sperm are consistent. Scatterplot compares changes to protein abundance in *Amh*:*Cre* cKOs (x axis) vs. *Sf1*:*Cre* cKOs (y axis). H) Histograms show changes to mitochondrial proteins (orange) in *rlim^Amh^* sperm, compared to changes to the remainder of the proteome. Note that lines are plotted on separate y axes – the right axis corresponds to the mitochondrial proteome. I) Effects of *rlim* cKO on levels of tRNA aminoacyl synthetases, revealing coordinated downregulation of synthetases for cytoplasmic tRNAs, coupled with upregulation of synthetases for mitochondrial tRNAs.

**Supplementary Figure S7.**
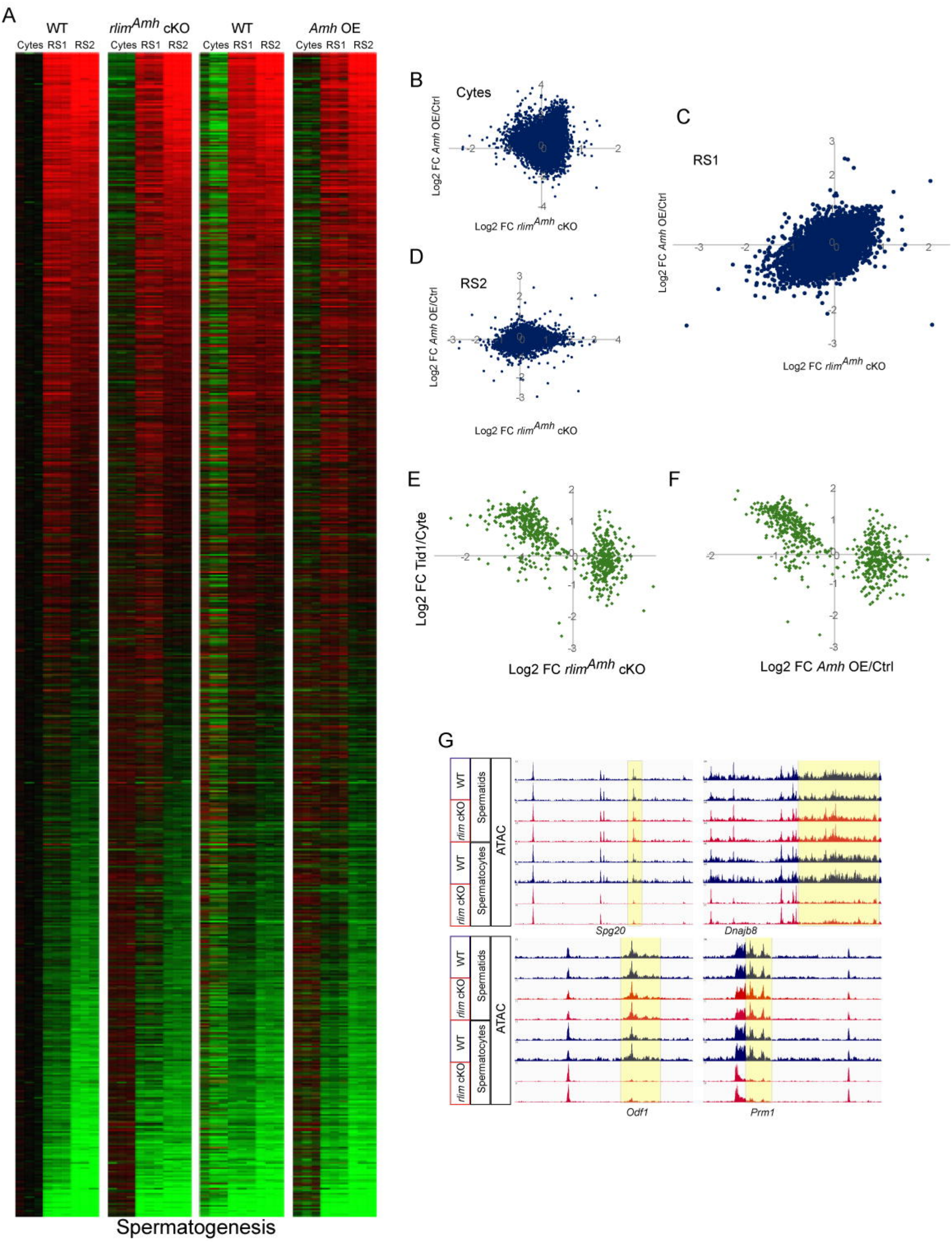
**Effects of *Amh* overexpression on developing germ cells** A) RNA-seq data for matched WT and *rlim^Amh^* cKO, and matched WT and *Amh* OE transgenic males, with primary spermatocytes and early and late round spermatids all normalized to the WT spermatocyte average. Beyond the clear batch effect artifact seen in two WT spermatocyte replicates matched with the *Amh* OE data, we note one key feature here: *rlim^Amh^* cKO spermatocytes broadly appear “delayed”, in the sense that they exhibit lower expression of the genes that are upregulated throughout spermatogenesis (top half), along with a subtle overexpression of genes downregulated during spermatogenesis (bottom half). This continues later in spermatogenesis, as for the transcriptional upregulation observed in WT early round spermatids (relative to spermatocytes) is modestly blunted in the *rlim^Amh^* cKO samples. B-D) Comparisons between *rlim^Amh^* cKO and *Amh* OE effects on gene regulation, for spermatocytes (B), early round spermatids (C), and late round spermatids (D). Note that effects of *Amh* overexpression via *rlim* cKO and via *Amh* overexpression transgene are consistent for early round spermatids (C), but uncorrelated for the other two developmental stages. E-F) Scatterplots show effects of *rlim^Amh^* cKO on gene expression (E, x axis), or *Amh* overexpression (F, x axis) compared to developmental effects on gene regulation between spermatocytes and early round spermatids on the y axis. In both cases, the anticorrelation confirms that mRNA abundance in *rlim* cKO germ cells is consistent with a delay in normal gametogenesis gene expression programs. G) ATAC-seq data for spermatocytes, and round spermatids, from WT and *rlim^Amh^* cKO animals. Examples show cases where spermatocytes from *rlim* cKO animals appear delayed relative to WT spermatogenesis, with regulatory elements already accessible in WT spermatocytes only opening up in *rlim^Amh^* cKO spermatids. Together, these data are most consistent with Rlim affecting germ cell size throughout gametogenesis. Given that we enrich germline populations using a size-based elutriation method, the apparent “delay” in *rlim^Amh^* cKO germ cells (E-F) is most consistent with cKO cells generally being larger throughout spermatogenesis.

